# C* spliceosome interface mutations and *YLPM1* loss drive aberrant splicing in cancer

**DOI:** 10.64898/2026.12.01.770565

**Authors:** Quinn Hauck, Jialiang Quan, Matthew McDonough, Jonathan P Staley, Matthew Stephens, Jingxin Wang, Yang I Li

**Affiliations:** Department of Human Genetics, The University of Chicago, Chicago, IL; Department of Chemistry, The University of Chicago, Chicago, IL; Committee in Cell and Molecular Biology, The University of Chicago, Chicago, IL; Department of Molecular Genetics and Cell Biology, The University of Chicago, Chicago, IL; Section of Genetic Medicine, The University of Chicago, Chicago, IL; Biohub Chicago, Chicago, IL

## Abstract

Splicing dysregulation is pervasive and therapeutically targetable in cancer, but only a few *trans*-acting drivers, such as *SF3B1*, have been characterized. Differential splicing analyses require sample groupings to be specified in advance, typically by mutation status in a candidate gene, and so they cannot recover programs driven by uncharacterized factors. Here we present Quetzal, a sequential matrix factorization approach that resolves axes of splicing variation from splice-junction counts alone, without phenotype labels or transcript annotation. We applied Quetzal to 10,608 TCGA tumor samples across 33 cancer types. Three genome-wide splicing programs were strongly associated with mutations in one or more trans-acting splicing factors. One recapitulated the *SF3B1* hotspot phenotype, recovering 52 of 53 annotated hotspot mutants. A second was associated with damaging mutations in four physically interacting exon-ligation spliceosome (C* spliceosome) proteins, NKAP, PRPF8, FAM50A, and SLU7, and is marked by cryptic 3′ splice-site use across tumor suppressors. A third was accounted for by *YLPM1* loss of function, which is associated with widespread disruption of long-intron splicing. Splicing-disrupted tumors are therefore more common than splicing-factor mutation rates imply, enlarging the candidate population for splicing-directed therapy.

## Introduction

Tumor transcriptomes carry large numbers of aberrant splicing events, many absent from matched normal tissue^1,2^. Of the small fraction of these dysregulated splicing events with known causes, most are attributable to mutations in a small set of splicing factors. These include recurrent hotspot mutations in *SF3B1*, *U2AF1*, *SRSF2*, and *ZRSR2*, which occur at high frequency in myelodysplastic syndromes and leukemias^3–5^. *SF3B1* mutations also recur in uveal melanoma (∼25%) and breast cancer (∼4%)^6–8^. These mutations impact a small selection of residues and produce defined, reproducible splicing effects. For example, substitutions between SF3B1 residues 620 and 781 disrupt branchpoint recognition and cause widespread use of cryptic 3′ splice sites^5,9^. Splice-factor mutations in cancers are promising clinical vulnerabilities, conferring synthetic lethal weaknesses^10^ and generating neoantigens now pursued as immunotherapy targets^11,12^. Each additional driver therefore delimits a further group of tumors with shared, potentially actionable splicing defects.

Still, most aberrant splicing in tumors has no known cause. It could arise from *cis*-acting variants that disrupt individual splice sites, or from alterations in *trans*-acting factors not yet linked to splicing dysregulation. These two potential sources yield distinct signatures in cancer transcriptomes. A *cis* variant typically disrupts a single site in a single tumor, whereas a *trans* alteration perturbs many sites at once and reproduces the same pattern in every tumor that carries it. Variants acting in *trans* therefore likely represent more impactful and broadly applicable therapeutic targets. The pool of candidate *trans* factors is large: the spliceosome assembles from five snRNPs and more than a hundred associated proteins. Outside the known hotspots, mutations in these genes are generally classified as passengers or variants of uncertain significance, yet most have never been surveyed for transcriptome-wide effects on splicing.

This gap follows in part from how splicing is analyzed. Because differential splicing methods compare predefined groups of samples^13–15^, discovery relies on the grouping, which in practice means faceting upon mutation status in a gene already suspected of causing aberrant splicing. Mutation status, however, is neither sufficient nor necessary for the splicing phenotype. Not all mutations in a splicing factor impair its function^5^, so samples classified as mutant often retain normal splicing. Conversely, mutations in distinct genes may converge on shared phenotypes: variants in *SUGP1* phenocopy *SF3B1* hotspot mutations through the two proteins’ joint role in branchpoint recognition^16,17^, which is hidden by differential splicing analyses restricted to *SF3B1*-mutant stratification. Frequency imposes a further constraint: a rare splicing effect distributed across tumor types is unlikely to reach significance within any individual cohort. Thus, misassignment and low frequency both attenuate the effect a contrast is designed to detect, while genes not nominated in advance are excluded from consideration altogether.

Here we present Quetzal, an unsupervised approach that identifies splicing programs directly from cohort-scale RNA-seq, without reference to sample labels. Quetzal first factorizes splice-junction counts within each gene, then aggregates the resulting per-gene signatures genome-wide, recovering coordinated splicing patterns ("genome-wide splicing programs" or GSPs) together with the samples in which they are active. This two-stage design is motivated by the insight that coordination across many genes in the same samples is what distinguishes a *trans*-acting factor from an accumulation of independent *cis* variants. Because Quetzal operates on junction counts alone, it requires no transcript annotation and scales to tens of thousands of samples. Applied to 10,608 TCGA tumors spanning 33 cancer types, Quetzal recovers the *SF3B1* hotspot phenotype *de novo* and identifies two further programs: one associated with mutations across four physically interacting proteins of the C* spliceosome, which catalyzes exon ligation, and one attributable to loss of YLPM1, a nuclear speckle protein with no previously reported role in splicing.

## Results

### Overview of Quetzal

Quetzal resolves splicing variation in two successive matrix factorization stages. The first summarizes the junction usage of each gene as a small number of junction groups—each a set of junctions that vary together across samples—and scores every sample for its use of each group (**Fig. 1a**). The second aggregates these per-gene scores across the genome into genome-wide splicing programs (GSPs)—each a weighted combination of junction groups from many genes—and outputs a set of scores per sample representing activity of each GSP. Quetzal operates directly on pre-processed junction counts (**Methods**) and accommodates cohorts that vary in tissue type, disease state and technical factors.

**Figure 1:**
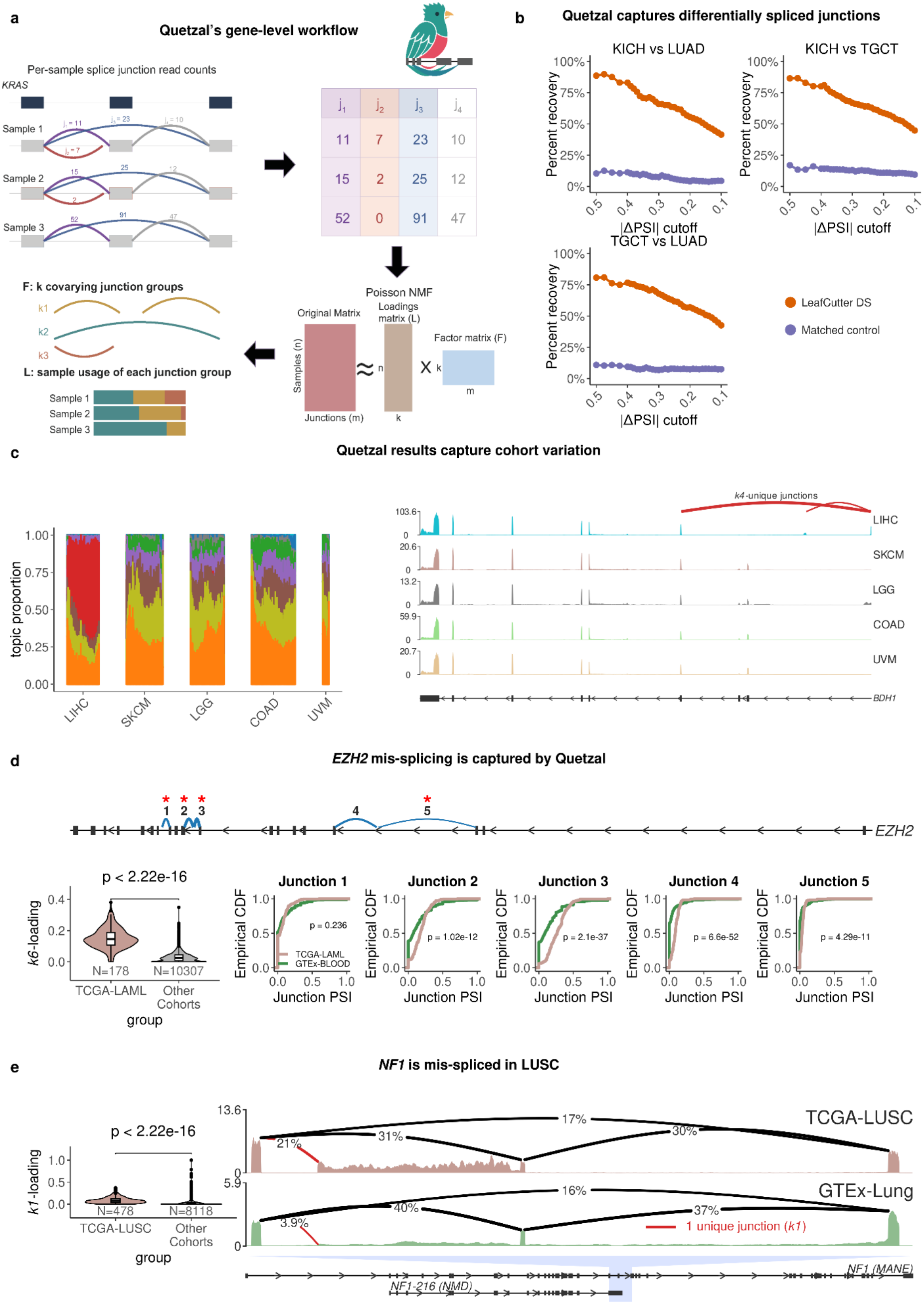
**a,** Overview of Quetzal’s gene-level factorization procedure. **b,** Recovery rate of differentially spliced junctions between three TCGA cohorts (testicular germ cell tumors (TGCT), lung adenocarcinoma (LUAD), kidney chromophobe (KICH)) by Quetzal (per-gene Poisson NMF, up to *k* = 10 factors per gene, fit across all TCGA tumor samples) as a function of decreasing |ΔPSI| (Percent-spliced-in) thresholds. A junction is considered recovered if, summed across the model factors in which it is a top loader (F-loading ≥ ½ × max-loaded junction), the between-cohort ratio of mean L-loadings is ≥ 1.5 in the direction of the leafcutter-called differential. **c,** Example of cohort-specific splicing; liver hepatocellular carcinoma (LIHC) samples utilize an alternative first exon and additional cassette exon. Left: Structure plot displaying multinomial topic model results derived from Poisson NMF across all TCGA tumor samples. Right: Gene coverage plotted for LIHC and other cancer type samples, unique junctions to the red junction group (*k4*) plotted in red. **d,** Top: Junctions unique to junction group upregulated in acute myeloid leukemia (LAML, *k6*) plotted over the MANE transcript model for *EZH2*. Bottom left: violin plot of *k6* multinomial topic model loadings. P-value from two-sided Wilcoxon rank-sum test. Bottom right: Empirical CDFs of junctions unique to *k6*. P-values are derived from beta-binomial generalized linear models. **e,** Left: violin plot as in **d** for *NF1*-*k1*. Right: Sashimi plot of region containing the single unique junction of *k1* for both LUSC and GTEx-LUNG samples. Black curves represent splice junctions, labelled with mean PSI levels. *NF1*-216 and the MANE-select transcript body are plotted beneath.

### Quetzal factors capture biological and technical variability in alternative splicing across samples

At the gene level, Quetzal applies a Poisson non-negative matrix factorization (NMF) with the number of latent components (*k*) specified *a priori* (Methods), decomposing the data into two interpretable outputs: junction groups (the F matrix), sets of co-varying junctions with scores representing each junction’s contribution to the group, and sample scores (the L matrix), which represent relative junction group usage within samples (**Fig. 1a**). This per-gene decomposition provides the foundation for the genome-wide stage (below), in which coordinated junction patterns are aggregated across genes into shared programs.

Two properties make the resulting representation independent of gene expression. First, because junction abundance scales with expression, Quetzal fits each gene separately rather than jointly across genes, so that only relative junction usage within a gene contributes to the fit. Second, Quetzal exploits the one-to-one mapping between Poisson NMF and the multinomial topic model^18^ to express each sample’s loadings as *k* proportions summing to one, so that samples are compared on relative usage of junction groups rather than on absolute counts.

We applied Quetzal’s gene-level pipeline to RNA-seq data from TCGA, a compendium of large cohorts of tumor samples spanning 33 different cancer varieties (36-1,144 cases), using junction read counts from Snaptron/recount3^19,20^. We excluded the small set of solid tissue normal samples included in TCGA. After filtering genes and samples with low junction counts, we retained 13,671 genes across 10,608 samples. For each gene, Quetzal selects the number of factors (*k*) based on the variance structure of the junction count matrix (Methods). The upper bound for *k* is set by the user; for ease of visualization, we capped *k* at ten.

As expected, many gene-level junction groups had similar scores across all samples. Other genes harbored junction groups detected only in a single TCGA cohort or in multiple cohorts from the same tissue type, likely reflecting biological variation between tissues (**Supplementary Fig. 1**). We also expected to see variability driven by technical factors, given the wide range of protocols used to generate TCGA RNA-seq data. Indeed, in some genes, samples sequenced with shorter reads (48–50 bp) clearly separated from those with longer reads (75–76 bp) (**Supplementary Fig. 1**).

To test whether Quetzal preserves cohort-specific splicing differences identified by LeafCutter, we compared pairwise LeafCutter results between three TCGA cohorts against the corresponding Quetzal factor loadings (Methods). A junction was counted as recovered when, summed across the factors on which it was a top loader (F-loading ≥ 0.5 × max), the mean per-cohort loading was higher in the LeafCutter-called-upregulated cohort by a fold-change of at least 1.5. Under this criterion Quetzal recovered 40–90% of differentially spliced junctions at |ΔPSI| ≥ 0.10, with recovery rising as the |ΔPSI| cutoff tightened (**Fig. 1b, Supplementary Fig. 2**). A PSI- and expression-matched control set recovered ∼10% independent of |ΔPSI| cutoffs, reflecting random chance (Methods). That Quetzal recovers these differences even when fitted jointly across all of TCGA, a deliberately stringent benchmark, indicates its low-dimensional representation preserves relevant pairwise signals.

Interpreting Quetzal’s raw output can be challenging, as many factors include constitutively spliced junctions that appear in multiple groups but do not distinguish them. To isolate the junctions that distinguish factors from each other, Quetzal adapts the Grade of Membership differential expression approach^21^ (GoM DE), identifying “unique junctions” that are differentially used within a factor relative to all others. Each factor is then summarized by two outputs: its unique junctions, which identify the splicing event(s) it represents, and its sample scores across TCGA, which show how events vary across tumors. In *BDH1*, for example, we identified a junction group specific to hepatocellular carcinoma (LIHC) that is driven by two unique junctions reflecting underlying differences in exon usage (**Fig. 1c**).

Quetzal therefore represents an efficient method to identify key splicing events driving differences across RNA-seq samples. For example, junction group *k6* in *EZH2*—a transcriptional regulator implicated and recurrently mutated in multiple cancers^22^—has significantly higher sample scores in acute myeloid leukemia (LAML) samples relative to other tumor types (two-sided Wilcoxon rank-sum test, p < 2.2 × 10^-16^, **Fig. 1d**). GoM DE identifies five junctions unique to *k6*, four of which always introduce premature termination codons (PTCs) when included (Methods). These results both recapitulate known PTC-generating mis-splicing of *EZH2* in AML^23^ and reveal additional PTC-generating junctions that extend *EZH2*’s effective loss-of-function burden in AML.

### Identification of cancer-type-specific alternative splicing events from TCGA

To identify cancer-type-specific splicing events genome-wide, we tested each junction group for elevated usage in each TCGA cohort relative to the rest of TCGA, controlling for sample-level covariates, and required its unique junctions to be elevated relative to matched GTEx tissue (Methods). This identified 4,281 junction groups in 3,368 genes, enriched for COSMIC Tier 1 cancer genes (182 genes, odds ratio 1.7, p = 3.6 × 10^-8^, χ^2^-test, **Supplementary Table 1**), including the *EZH2*-*k6* program described above.

The clearest example is a lung squamous cell carcinoma (LUSC)–specific junction group in *NF1*, a tumor suppressor frequently mutated in non-small cell lung cancer^24,25^. Its unique junction defines an exon bearing a premature termination codon, used in only one GENCODE isoform, which is tagged as nonsense-mediated decay (NMD). Its inclusion is over fivefold higher in LUSC than in the GTEx lung cohort (beta-binomial generalized linear model, p = 3.5 × 10^-86^; **Fig. 1e**). Because transcripts using this junction are routed into a severely truncated isoform, its elevated use is expected to lower full-length *NF1* expression. This would extend *NF1*’s effective loss of function in LUSC beyond what its mutation rate alone would indicate, as observed for *EZH2* in AML.

Comparable events recur across cancer genes (**Supplementary Fig. 3**), including two junctions in *TCF12*—frequently mutated in anaplastic oligodendroglioma^26^—that are upregulated in glial cancers; an alternative first exon in the colorectal oncogene *SRC*^27^, used many-fold more in colon adenocarcinoma than in GTEx colon tissue; and multiple junctions in the tumor suppressor *SETD2* upregulated in LAML, two predicted to induce NMD and thereby compound the loss-of-function burden characteristic of *SETD2* in AML^28^. Thus, cancer-associated splicing extends well beyond the events currently catalogued.

### Genome-wide factorization maps splicing alterations reflecting both known and unknown drivers of variation

To identify global splicing programs, Quetzal aggregates gene-level splicing variation, as represented by the sample scores indicating junction group usage in each gene, into a single low-dimensional representation (**Fig. 2a**). After filtering to prevent low-coverage samples from dominating the variance, Quetzal applies Empirical Bayes matrix factorization to the resulting matrix (Methods). Like Quetzal’s gene-level analysis, this stage has two outputs: an F matrix, which defines a set of genome-wide splicing programs (GSPs), representing weighted combinations of single-gene junction groups, and an L matrix, which reflects how strongly each program is active in each sample. Each GSP describes a coordinated splicing pattern encompassing multiple genes across the entire genome and identifies the gene-level junction groups contributing to that pattern. Factors are added iteratively, such that lower-numbered GSPs generally explain more variance than higher-numbered GSPs, and each GSP is normalized such that the highest-loaded sample receives a score of 1 for that GSP.

**Figure 2:**
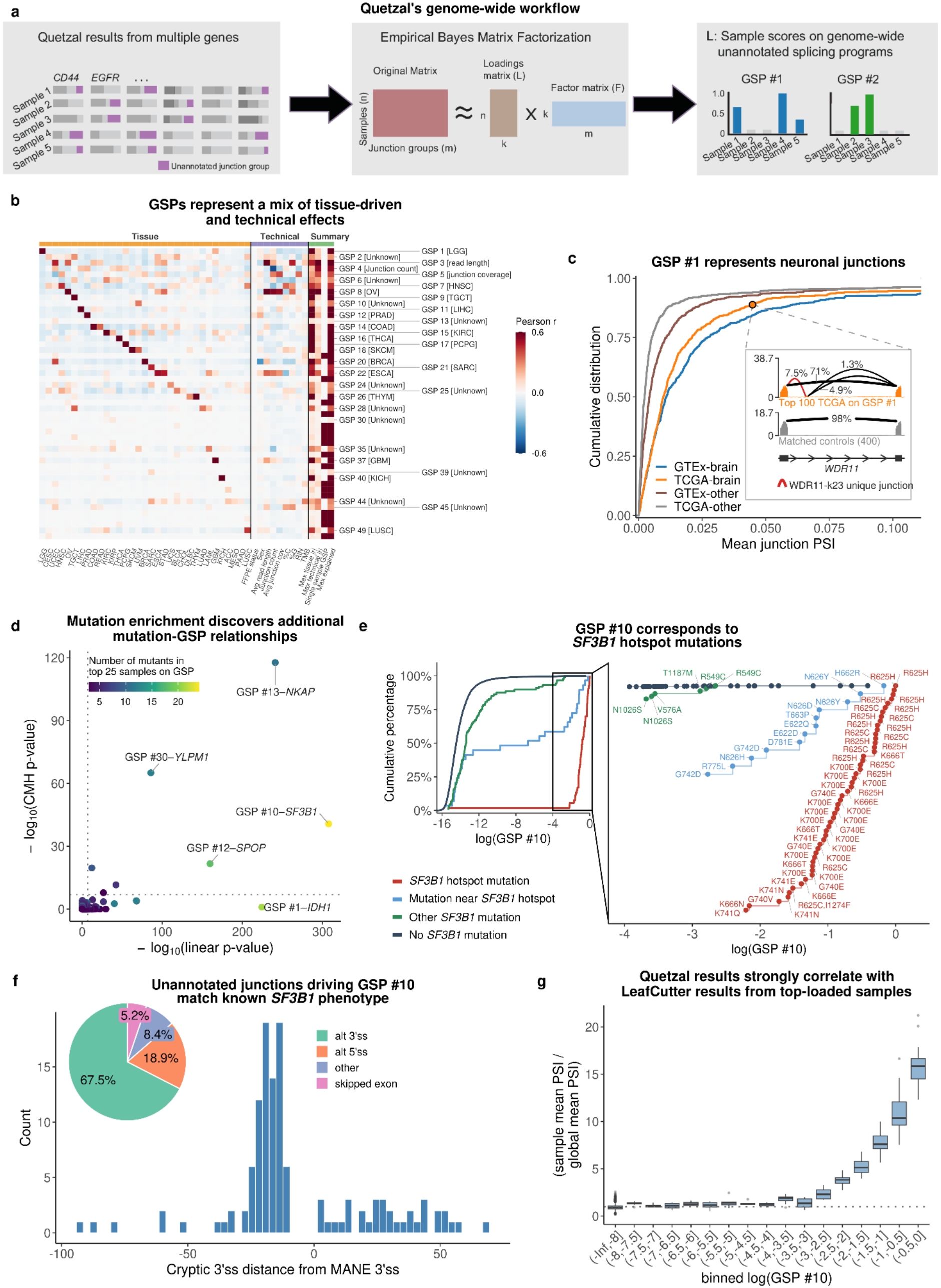
**a,** Overview of the generation of genome-wide splicing patterns using EBMF. **b,** Heatmap showing correlation of the top 50 GSPs with a panel of biological and technical covariates. Single sample GSPs are those whose highest-loaded sample has over five-fold the loading of the third highest-loaded sample. **c,** Empirical CDF (ECDF) of PSI of the top unannotated junction from each genome-level junction group with loading >1 in GSP #1 (N = 729), inset: Sashimi plot of the region surrounding the driving junction of *WDR11*-k23, the junction group with the third largest intensity on GSP #1. **d,** Scatter plot of mutation enrichment results upon the top 50 GSPs. Linear p-value refers to the p-value of the relevant mutation status in a linear model regressing GSPs onto a panel of covariates and mutation status. CMH p-value refers to a one-sided Cochran–Mantel–Haenszel test for enrichment of genic mutations in the top 25 samples upon a GSP. **e,** CDF of the log-loadings upon GSP #10, colored by *SF3B1* mutation status. **f,** Histogram of 3’ss position relative to MANE annotated 3’ss of the alternative 3’ss events from the top unannotated junctions underlying GSP #10. Inset: pie chart of splice events represented by these junctions. **g,** Serial boxplots of fold-change in mean PSI (from LeafCutter results) over the top 500 differentially spliced junctions representing alternative 3’ss from LeafCutter results, binned by log(GSP #10).

We subjected the single-gene junction groups identified from TCGA data to genome-level Quetzal analysis to uncover GSPs associated with cancer. For this stage, we increased the maximum gene-level *k* to 32 and the minimum total variance explained from 99% to 99.99%, enabling us to capture splicing effects that may be subtle but informative. We also restricted our analysis to prioritize unannotated junctions (as annotated by Snaptron, Methods), since unannotated junctions are more likely to represent cryptic, dysregulated events than annotated junctions—including those arising from splicing factor mutations. The resulting GSPs can thus serve as signals of unknown, potentially pathogenic dysfunction in splicing mechanisms.

To identify what drives each GSP, we regressed sample-level GSP scores on pre-specified covariates such as TCGA cohort and GC content **(Fig. 2b)**, revealing the major sources of genome-wide splicing variation and the junctions contributing to each. Three sources emerged: tissue type, technical artifacts, and individual outlier samples.

That tissue type emerges as a major driver of GSPs indicates that cryptic splicing patterns vary with tissue-specific splicing factor concentrations. For example, GSP #1 scores highly in brain-derived samples (e.g. lower-grade gliomas) and is composed of junctions consistently used in TCGA and GTEx brain cohorts but rarely elsewhere (**Fig. 2b, c**). We also identified several GSPs driven by technical factors, such as GSP #3, which captures RNA-seq read length, and is driven by junctions detectable in 75–76 bp reads but missing from 48-50 bp ones (**Fig. 2b, Supplementary Fig. 4**). Finally, most GSPs beyond the top 32 were driven by a single high-weight sample (**Supplementary Fig. 5**), reflecting a known limitation of matrix factorization: a factor devoted to a single extreme sample can improve the fit more than one capturing a weaker effect shared across many samples. We therefore capped the number of GSPs analyzed at 50.

Of the top 50 GSPs, 38 mapped to expected sources of variation: tissue type, technical artifacts, or single-sample outliers. The remaining 12 did not. Several sat among the top 10 GSPs and contributed substantially to overall splicing variation, yet showed only weak, diffuse correlations with any pre-specified covariate (e.g. GSP #6). Others showed no correlation at all (e.g. GSP #30). Because these programs are unlikely to reflect known biological or technical factors, they represent the most promising candidates for identifying novel drivers of aberrant splicing in cancer.

### GSPs recover splicing factor mutant phenotypes in TCGA

As discussed, one major driver of genome-wide dysregulation of splicing in cancer is recurrent mutations in splicing factors. To test whether any of the 12 unexplained GSPs reflect splice-factor-mutant effects, we used a linear model to identify correlations between GSP sample scores and the presence of damaging mutations annotated in the PanCanAtlas and Genomic Data Commons (AlphaMissense^29^ score > 0.9) in individual genes, while controlling for covariates. We also tested for enrichment of mutations among the 25 highest scoring samples for each program (**Fig. 2d, Methods**). This analysis revealed five GSPs with strong mutation associations: GSP #10 (*SF3B1*), GSP #13 (*NKAP*), GSP #30 (*YLPM1*), GSP #12 (*SPOP*), and GSP #1 (*IDH1*). We first focus on GSP #10 and *SF3B1*.

While nearly all TCGA samples scored very lowly on GSP #10, a small subset showed strikingly high scores. These high-scoring samples were strongly associated with *SF3B1* mutations across TCGA cohorts (**Fig. 2e**). This association is consistent with the known biology of *SF3B1*. SF3B1 is a core spliceosomal component that, with U2AF2, recognizes the branchpoint and helps ensure canonical 3′ splice site selection^30,31^. Oncogenic hotspot mutations between amino acids 620 and 781 disrupt HEAT domain repeats and impair this activity, producing widespread aberrant 3′ splice site usage^4,5,9^. These mutations recur across multiple cancers, including uveal and skin melanomas, leukemias, and breast cancer.

Analysis of the top-scoring GSP #10 samples and their driving splice junctions recapitulates the known molecular function of SF3B1. The highest GSP #10 loadings are nearly exclusive to samples with annotated *SF3B1* hotspot mutants, and the program’s driving junctions are predominantly alternative 3′ss, strongly enriched for upstream 3′ss selection (**Fig. 2f**), matching the established hotspot phenotype. These junctions significantly overlap differential splicing detected from prior analyses comparing *SF3B1* mutants to wild-type controls (**Supplementary Fig. 6**).

Beyond recapitulating known biology, GSP #10 nominates additional samples with *SF3B1*-hotspot-like splicing but no canonical hotspot mutation. Two unrelated p.R549C tumors (outside the canonical hotspot) scored nearly as high as *bona fide* hotspot mutants (**Fig. 2e**), as did a near-hotspot p.R775L mutant (**Fig. 2e**), implying these variants produce a hotspot-like phenotype; conversely, two p.Y765C tumors within the hotspot region scored like wild-type *SF3B1* samples (**Supplementary Fig. 7**). Distinguishing between samples like these on a cohort-wide scale is only possible with an unsupervised approach like Quetzal. Because *SF3B1*-mutant tumors carry distinct synthetic-lethal vulnerabilities^10,32^, stratifying patients by splicing phenotype rather than mutation position alone is expected to improve their identification.

To confirm that GSP #10 captures meaningful and quantifiable differences in genome-wide splicing behavior, we benchmarked our method against LeafCutter. Specifically, we performed differential splicing between the thirty samples with the highest GSP #10 loadings against ninety tissue- and read-length-matched controls (30v90) with low loadings of GSP #10 (**Supplementary Fig. 8**). GSP #10 magnitude correlated strongly with these differential splicing results, extending well beyond the thirty top-loading samples, evidence that Quetzal’s low-dimensional representation faithfully recovers genome-wide splicing differences (**Fig. 2g**). Additionally, unannotated junctions in single-gene junction groups with high intensities upon GSP #10 are strongly enriched in these LeafCutter results **(Supplementary Fig. 9).**

GSP loadings are continuous and often lack a natural threshold: the highest-loading samples show severe splicing disruption and the lowest show none, but many intermediate samples cannot be assigned by inspection. To classify them, we trained a support vector machine on the LeafCutter differential splicing results separating the high- and low-loading extremes, then projected the intermediate samples onto the resulting decision boundary (**Methods**). Samples on the positive side of the boundary are hereafter termed "phenotype-positive". For GSP #10 this identified 101 phenotype-positive samples, approximately 1% of those processed, including 52 of 53 annotated *SF3B1* hotspot mutants, 11 near-hotspot mutants, and both p.R549C samples. Supporting these calls, *SF3B1* mutations were also enriched among the 50 samples closest to, but below, the decision boundary, none of which were used to train the classifier (p = 1.6 × 10^-4^, one-sided Fisher’s exact test).

Still, many phenotype-positive samples carry no annotated *SF3B1* hotspot mutation yet show upregulation of the same unannotated 3′ splice sites as *bona fide* hotspot mutants. The GSP #10 splicing phenotype occurs in roughly twice as many samples as those that carry an annotated hotspot mutation. Several of these samples carry mutations in *SUGP1*, which encodes an SF3B1 partner in branchpoint recognition^16^. *SUGP1* mutants are enriched on GSP #10 at lower loadings than *SF3B1* hotspot mutants (**Supplementary Fig. 10**), consistent with prior reports that they partially phenocopy the hotspot phenotype^33^. Re-examining paired exome and RNA-seq data, we recovered three further samples carrying *SF3B1* or *SUGP1* mutations missed by the original annotations (**Supplementary Table 2**, **Methods**). In total, 77 of the 101 phenotype-positive samples carry a detectable *SF3B1* (aa 549–800) or *SUGP1* mutation, a striking convergence given that the analysis began with no prior knowledge of either gene’s involvement. This is the situation that motivates a phenotype-first approach: a contrast defined by *SF3B1* mutation status would have failed to identify *SUGP1* mutants and other affected samples without annotated hotspot mutations.

Not every GSP–mutation association reflects splicing dysregulation. Two associations, *IDH1* with GSP #1 and *SPOP* with GSP #12 (**Fig. 2d**), involve genes that do not encode splicing factors but have been linked to splicing changes in cancer^2,34^. Both mutations are largely confined to one cohort (lower grade glioma: LGG and prostate adenocarcinoma: PRAD), and each GSP loads highly across that cohort regardless of mutation status. Mutant tumors differed only modestly from wild-type tumors within these cohorts, and *IDH1* p.R132 tumors outside the brain showed no GSP #1 elevation (**Supplementary Note 1**). Direct comparisons of mutant and wild-type tumors within LGG and PRAD did identify reproducible splicing differences, but these were small, confined largely to low-usage junctions. We therefore interpret these associations as signatures of the molecular subtypes that *IDH1* and *SPOP* mutations define rather than as splicing effects of the mutations themselves, and do not consider them further.

### Mutations in four physically interacting C* spliceosome proteins converge on GSP #13

Beyond mutations defining known cancer subtypes or constrained to a single TCGA cohort, two associations stood out. The first, GSP #13, was associated with *NKAP*: seven of its ten highest-loading samples carried an *NKAP* mutation, against a TCGA-wide *NKAP* mutation rate of approximately 1% (**Fig. 2d, 3a**). NKAP was originally identified as an NF-κB activator^35^, localizes to nuclear speckles, and was recently resolved as a component of the catalytic C* and post-catalytic P spliceosomes^36,37^. Mutations in high-loading samples cluster in the C-terminal region, including three at p.R368 and five at p.R402, the two most recurrently mutated NKAP residues in TCGA and COSMIC (**Fig. 3b**), a pattern of residue-level recurrence reminiscent of *SF3B1*. Mutations elsewhere in *NKAP* are also present in TCGA but show no GSP #13 elevation (**Fig. 3a**, **Supplementary Fig. 11**), indicating that the association tracks a specific region of the protein rather than the gene as a whole. *NKAP* mutations have not previously been linked to splicing dysregulation.

**Figure 3:**
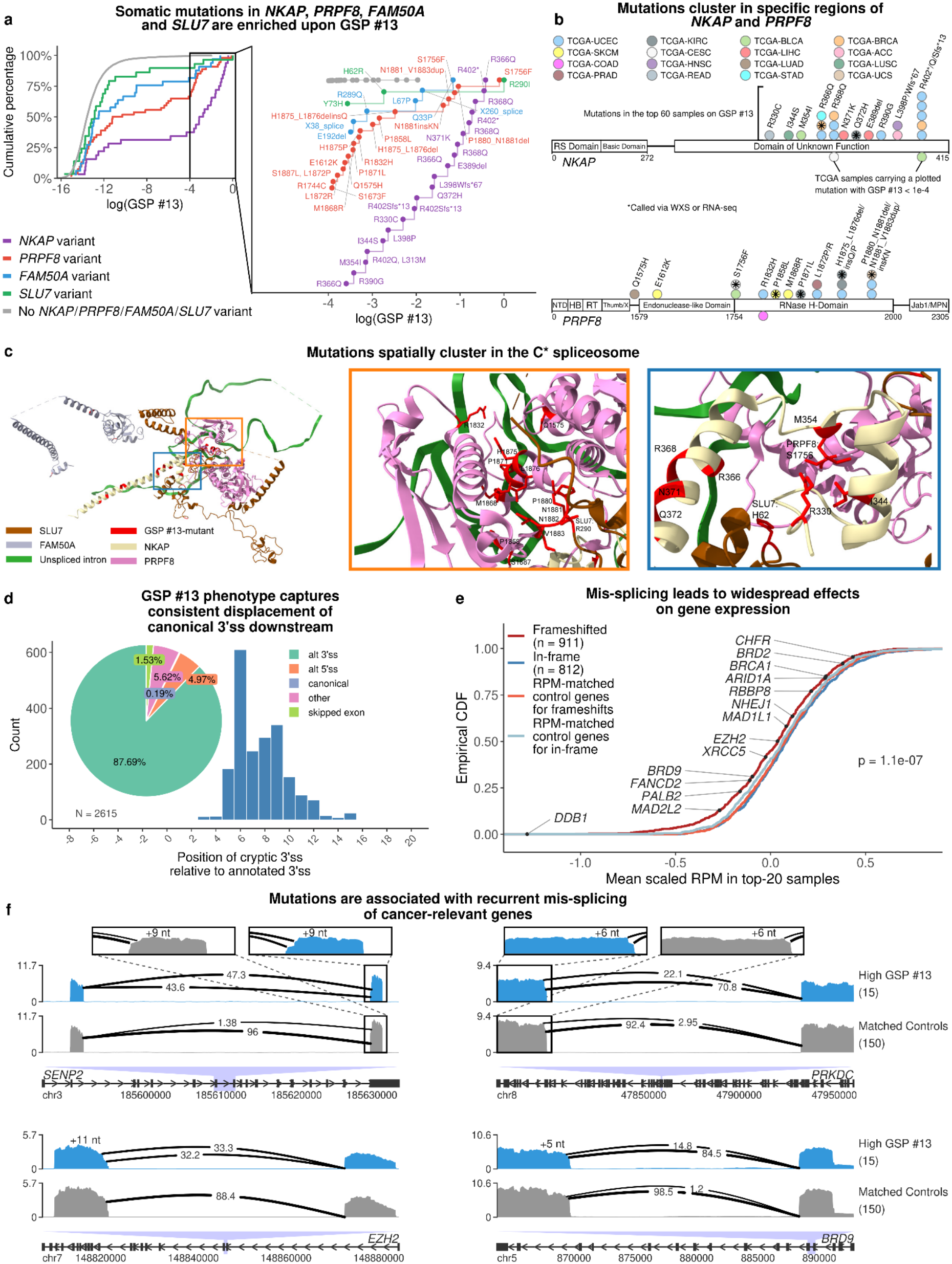
**a,** ECDF of GSP #13 over all TCGA samples, zoomed. Labels are mutations in protein coordinates. **b,** NKAP C-terminal (residues 300–413) and PRPF8 RNase H-region (residues 1570–1900) mutations in the top 60 samples on GSP #13, shown over their respective protein domains^38,39^ (coordinates not to scale); each sample contributes one mutation, and asterisks mark mutations called via WXS or RNA-seq. Below the line: other TCGA samples carrying exactly the same mutation as a top-60 sample with no detectable phenotype (GSP #13 < 1×10⁻⁴). **c,** Cryo-EM structure of the C* spliceosome (PDB 8C6J, ChimeraX), showing selected components. Insets highlight two clusters of GSP #13-associated mutations, rotated for visualization with respect to the rightmost figure, with the affected residues labelled. **d,** Histogram of relative position of alternative 3’ splice site vs. MANE 3’ splice site used for junctions matching a 5’ coordinate of an intron from a MANE transcript, junctions included if members of a significant intron cluster and ΔPSI > 1%, fold-change (FC) > 2.5. Zoomed between −8 and +20 nucleotides around the MANE 3’ splice site. Inset: Breakdown of differentially spliced junctions, categories assigned relative to MANE introns. **e,** ECDF of gene expression (RPM scaled by cohort) over genes with differentially spliced alternative 3’ss (ΔPSI > 1%, FC > 2.5, 20v60), faceted by whether that displacement is a multiple of three (in-frame) or not (frameshifted). Controls are genes matched for median RPM across these samples. Selected genes with splicing-induced frameshifts labelled at their corresponding contribution to the CDF. One-sided Wilcoxon rank-sum p-value shown. **f,** Sashimi plots of indicated genes over regions containing leafcutter-significant upregulated 3’ss. Boxes reflect zoom over the 3’ss region of the top two plots.

Unlike GSP #10, where the highest-loading samples are almost entirely accounted for by annotated *SF3B1* hotspot mutations, many top-scoring GSP #13 samples carried no annotated *NKAP* mutation. We reasoned that mutations in functionally related proteins might phenocopy the effect of *NKAP* mutations, as *SUGP1* mutations do for *SF3B1*. Restricting to samples without *NKAP* mutations, we found that the top 50 samples on GSP #13 were significantly enriched for mutations in three further spliceosomal genes: *PRPF8*, *FAM50A* and *SLU7* (adjusted p = 4.0 × 10⁻⁹, 2.2 × 10⁻¹⁵ and 6.2 × 10⁻⁵ respectively, one-sided CMH test; Methods). The other two genes reaching significance co-occurred with mutations in these three (**Supplementary Fig. 12**).

Strikingly, all three proteins sit directly adjacent to NKAP in the cryoEM structure of the C* spliceosome^36^. PRPF8, the human homolog of Prp8, scaffolds the C* complex and contacts NKAP through its C-terminal RNase H-like domain, and *PRPF8* mutations in high-loading samples cluster at that interface (**Fig. 3b**), including p.H1875 indels, which occur only twice in TCGA but in both cases with high GSP #13 loading. SLU7 contacts both NKAP and the unspliced intron and is mutated in three high-loading samples. FAM50A binds the same region, though its six mutations show no clear spatial clustering. These mutations therefore converge not on a gene but on a contiguous area of the catalytic spliceosome.

Re-examining paired tumor–normal exome and tumor RNA-seq data from samples with GSP #13 > 0.01, and applying the identical calling pipeline to matched controls (Methods), we recovered seven further somatic mutations in *NKAP* and *PRPF8*, four at residues already mutated in other samples, together with one new *FAM50A* variant (p.Q33P); the same pipeline recovered no mutations among controls (**Supplementary Table 2**). Including these, 41 of the top 50 GSP #13 samples (82%) carry a damaging mutation in one of the four genes, and 32 (64%) carry one specifically in the NKAP C-terminal domain or the PRPF8 RNase H-like region, against TCGA backgrounds of 2.7% and below 1% respectively. As an illustrative case, the highest-loading sample on GSP #13 carries *SLU7* p.R290I, the sole annotated occurrence of this substitution in TCGA, at a residue directly adjacent to mutated NKAP and PRPF8 residues in the assembled C* spliceosome (**Fig. 3c**). Together, these results identify GSP #13 as the splicing signature of this mutated interface.

### C* phenotype frameshifts cancer genes through minor 3′ splice-site displacement

Consistent with the regional clustering of mutations in the C*-spliceosome, the unannotated junctions underlying GSP #13 were strongly enriched for alternative 3′ splice-site selection (**Supplementary Fig. 13a**). To characterize the phenotype fully, we compared the top GSP #13 samples with matched controls using LeafCutter (**Methods**). As for GSP #10, LeafCutter effect sizes correlated with GSP #13 loadings, and the program’s driving junctions were concordant with the LeafCutter calls (**Supplementary Fig. 13c**). Cohort-matched control LeafCutter runs identified very few significant results, confirming GSP #13 captures severe splicing disruption (**Supplementary Fig. 8**).

Alternative 3′ splice-site events accounted for 88% of upregulated differentially spliced junctions (n = 2,293; fold-change ≥ 2.5, ΔPSI ≥ 1%; **Fig. 3d**, inset). Almost all lay directly downstream of a canonical 3′ splice site, with 87% falling between 5 and 12 nucleotides downstream (**Fig. 3d**). Alternative 3′ss usage was visibly enriched at multiple-of-three distances from the canonical site, likely reflecting a detection bias against frameshifts: NMD-targeted events have lower steady-state PSI and are harder to detect than frame-preserving shifts^40^. Even so, many events were detected at non-multiple-of-three distances, introducing frameshifts predicted to trigger NMD, and genes containing these junctions showed markedly reduced expression in high-loading samples (p = 1.1 × 10⁻⁷, one-sided Wilcoxon rank-sum test; **Fig. 3e**, **Supplementary Fig. 14**). A notable example among them is DDB1, a core component of the UV-DDB complex required for nucleotide excision repair. Beyond triggering NMD, alternative 3′ss usage led to short deletions and altered UTRs across the transcriptome (**Supplementary Fig. 15).**

Both frame-preserving and frame-disrupting displacements occur in genes with established roles in cancer (**Fig. 3f**). Frame-preserving displacements in *SENP2* and *PRKDC* remove several amino acids from the protein product. Frame-disrupting displacements recur in *EZH2*, which we found above to be frequently mis-spliced in LAML and which is mis-spliced again here at a site 11 nucleotides downstream of the canonical 3′ splice site. *BRD9* carries an upregulated 5-nucleotide displacement (**Fig. 3f**), and is also mis-spliced in *SF3B1*-mutant cancers, where its aberrant splicing promotes tumor growth^7^. That *EZH2* and *BRD9* are mis-spliced both here and in cancers carrying unrelated splicing aberrations suggests that distinct spliceosomal perturbations converge on an overlapping set of vulnerable genes, even where the cryptic sites they activate differ.

The same pattern recurred across DNA repair genes. An alternative 3′ splice site in *MMS19* was upregulated more than tenfold in the top 20 GSP #13 samples, yielding a four-amino-acid deletion, and comparable displacements affected *BRCA1*, *ERCC2*, *XRCC3* and *XRCC1*. Together with *DDB1*, the affected genes span several distinct DNA repair pathways. In total, 80 COSMIC Tier 1 genes carried recurrent GSP #13-associated 3′ splice-site displacements (**Supplementary Table 3**).

We applied our SVM classifier to estimate the prevalence of the C* spliceosomal phenotype across TCGA (Methods). This identified 54 phenotype-positive samples, of which 40 carried a detectable mutation in *NKAP*, *PRPF8*, *FAM50A* or *SLU7*; the remainder may carry low-frequency variants or disruptions not captured by exome and RNA-seq calling. Uterine corpus endometrial carcinoma was the only significantly enriched cohort (19 samples, 3.8%; one-sided Fisher’s exact test, p = 7.4 × 10^-12^), though the 54 samples spanned seventeen solid tumor cohorts, underscoring the phenotype’s pan-cancer nature. Among intermediate samples not called phenotype-positive, the 50 closest to the decision boundary were still enriched for annotated C* spliceosomal mutations (one-sided Fisher’s exact test, p = 8.8 × 10^-4^), suggesting that our estimation of phenotype prevalence is conservative.

Taken together, these results identify a coherent class of splicing-disrupting cancer mutations affecting the NKAP–PRPF8–SLU7–FAM50A interface. Distinct mutations across four physically interacting C* spliceosomal proteins converge on a single pan-cancer 3′ splice-site phenotype, recovered directly from RNA-seq with no prior knowledge that these genes were involved in splicing dysregulation.

### *YLPM1* loss of function causes widespread disruption of long-intron splicing

A second pan-cancer program, GSP #30, was associated with mutations in *YLPM1* (**Fig. 4a**). Seven of its ten highest-loading samples carried an annotated *YLPM1* nonsense or frameshift mutation, and an eighth carried a likely loss-of-function splice-site variant (**Supplementary Fig. 16**), against a *YLPM1* loss-of-function rate of 1.2% across TCGA. Unlike the missense mutations underlying GSP #13, these variants are unambiguously inactivating. Re-examining paired exome data as for the previous programs, and applying the identical calling pipeline to matched controls (Methods), we identified two further mutants, so that all 13 highest-loading samples on GSP #30 carry a *YLPM1* loss-of-function variant (**Fig. 4a**; **Supplementary Table 2**); we found no mutants in the controls.

**Figure 4:**
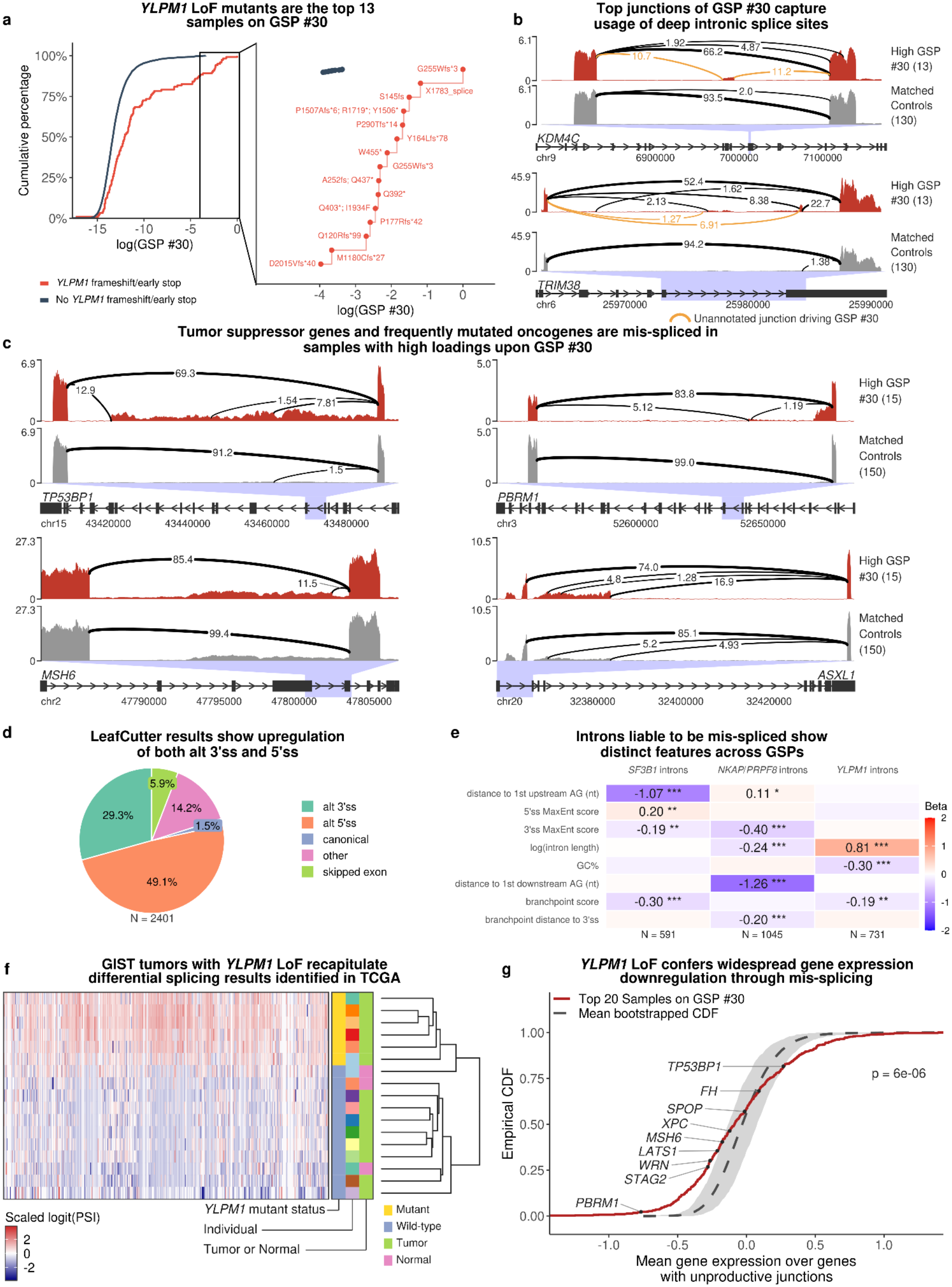
**a,** Left: ECDF of GSP #30 over all TCGA samples. Right: Zoomed ECDF of box indicated in left CDF. Labels are *YLPM1* mutations in protein coordinates. **b,** Sashimi plot of two genic regions (*TRIM38, KDM4C*) containing unannotated junction groups with high intensities on GSP #30. Only junctions with >1% PSI in the respective condition are plotted. **c,** Sashimi plots of indicated genes over regions containing LeafCutter-significant differential splicing results. **d,** Pie chart as in figure 3d. **e,** Results of three generalized linear models distinguishing MANE introns that are mis-spliced vs. background introns matched for PSI and junction reads per million (RPM) across TCGA, one for GSP #10 introns (*SF3B1*), one for GSP #13 introns (*NKAP*/*PRPF8*) and one for GSP #30 introns (*YLPM1*). Introns included were MANE introns with an alternative 3’ss upregulated in leafcutter results for GSP #10/#13 samples, and those with an alternative 3’ss or alternative 5’ss upregulated in leafcutter results for GSP #30 samples (ΔPSI > 1%, FC > 2.5, 20v60). Only junctions with available branchpoint data were used. **f,** Heatmap of junction PSI in GIST samples from Xie et al. over differentially spliced junctions in top GSP #30 samples in TCGA. (alt 3’ and 5’ss, ΔPSI > 5%, FC > 2.5, 20v60) **g,** Expression of genes carrying *YLPM1*-associated unproductive junctions. Red curve: empirical CDF over the 537 genes with a differentially spliced unproductive (LeafCutter2) junction in the top GSP #30 samples (alt 3’ss or 5’ss, ΔPSI > 1%, FC > 2.5, 20v60), of each gene’s mean expression (RPM z-scored within TCGA cohort) across the top 20 samples on GSP #30. Dashed curve: mean ECDF over 100 random sets of 20 TCGA samples matched to the cohort composition of the top 20; grey band, 95% interval. Selected tumor suppressors are labelled. P-value from a one-sided Wilcoxon rank-sum test.

YLPM1, an RNA-binding protein also known as ZAP/Zap3, localizes to nuclear speckles^41^, placing it at the hub of splicing factor activity. YLPM1 immunoprecipitates with splicing factors including KHDRBS1 and RBMX in a nucleic acid-dependent manner^42^. Despite these links, and a separate reported role in telomerase regulation^43^, YLPM1 has to our knowledge never been shown to function in mRNA splicing. This gap is notable because inactivating *YLPM1* mutations have recently been identified as recurrent drivers in gastrointestinal stromal tumors (GISTs, 10-28%)^44,45^, clonal hematopoiesis, and myelodysplastic syndromes (MDS, 1.3%)^46,47^. Yet, the mechanism by which their loss contributes to these diseases has remained unclear.

The GSP #30 phenotype differs from those of GSPs #10 and #13. Its gene-level junction groups reflect disruption across entire introns rather than shifts at single splice sites, sometimes capturing multiple unannotated junctions in a single junction group (**Supplementary Fig. 13b**). These disrupted introns were typically long (>5 kb). The resulting splicing aberrations included intron retention and cassette exon inclusion (**Fig. 4b**). LeafCutter analysis of the top GSP #30 samples against matched controls, performed as for the previous programs, recovered thousands of upregulated junctions sparsely used in controls; many of these junctions use deep intronic sites as both novel donors and acceptors, frequently coupled with intron retention (**Fig. 4c,d; Supplementary Fig. 17**). This is unlike GSPs #10 and #13, both of which show concentration in a single event class.

To identify the intron features distinguishing GSP #30–disrupted splicing from background, we assembled 731 disrupted introns with branchpoint information available from CoLa-seq^48^ (Methods). Compared with PSI- and expression-matched background introns, introns disrupted by *YLPM1* LoF were longer (median 5.6 kb versus 1.8 kb; p = 1.4 × 10^-43^, two-sided paired Wilcoxon signed-rank test) and lower in GC content, though the GC effect may be secondary, since GC content is negatively correlated with intron length^49^ (**Fig. 4e**). Repeating this comparison for GSPs #10 and #13 revealed that each aberrant splicing program is distinguished from background splicing by genomic features: *SF3B1*-associated introns by the 3’ss distance to an upstream AG and C*-associated introns by the 3’ss distance to a downstream AG (**Fig. 4e**).

Together with YLPM1’s nuclear speckle localization and RNA-recognition motif, these results are consistent with a role in the splicing of long introns that is lost when the protein is inactivated. The resulting disruption is widespread and, as we show below, depletes the transcripts of multiple tumor suppressors, which offers a mechanism for the selection of *YLPM1* loss in cancer.

### *YLPM1* loss mis-splices *ASXL1*, *PBRM1* and other tumor suppressors

LeafCutter identified aberrant splicing in several cancer-relevant genes in high-GSP #30 samples. *MSH6*, a mismatch repair gene whose inactivation causes Lynch syndrome^50,51^, showed cryptic splicing coupled with intron retention (**Fig. 4c**). *TP53BP1*, which is required for normal p53 activity^52^ and is recurrently lost across tumor types^53,54^, showed recurrent intron retention together with use of multiple cryptic splice sites within the same intron. In *ASXL1*, whose truncating gain-of-function mutations are among the most common MDS drivers (18%)^55,56^, high-GSP #30 samples upregulated a junction joining an apparent alternative first exon to the canonical second exon (**Fig. 4c**). Although the coding consequence of that exon is unclear, disruption of *ASXL1* splicing offers a candidate mechanism linking *YLPM1* inactivation to clonal hematopoiesis and MDS.

One of the most compelling cases is *PBRM1*. An aberrant 5′ splice site was upregulated in high–GSP #30 samples (**Fig. 4c**), together with an upstream alternative 3′ splice site and pervasive intron retention or alternative polyadenylation near the canonical exon boundary. *PBRM1* expression was markedly reduced in the top 20 GSP #30 samples (**Fig. 4g**), as expected from transcript degradation by NMD. Because truncating *PBRM1* mutations are the second most common driver in clear cell renal cell carcinoma^57^, *YLPM1* loss may phenocopy *PBRM1* inactivation in that tissue. Consistent with this, 5 of the top 13 GSP #30 samples, all of which carry detectable *YLPM1* loss-of-function, are kidney renal cell carcinoma tumors (KIRC, 38% against 5% of TCGA; p = 0.0003, one-sided Fisher’s exact test).

Many additional tumor suppressors were recurrently mis-spliced in *YLPM1* LoF tumors (e.g., *NF1*, *TSC1*, *WRN*, *ATRX*), and these represent only a small fraction of the thousands of introns disrupted (**Supplementary Table 3**). Genes harboring non-coding mis-spliced junctions were also broadly downregulated in high-GSP #30 samples (p = 6.0 × 10^-6^, one-sided Wilcoxon rank-sum test; **Fig. 4g**). Even at stringent thresholds (ΔPSI > 10%, FC > 2.5), 197 junctions remained differentially spliced-in in protein-coding genes, indicating that *YLPM1* loss drives splicing disruption on a scale comparable to canonical splicing-factor mutations (256 and 210 recovered under the same thresholds for GSPs #10 and #13).

### The *YLPM1* splicing phenotype tracks biallelic *YLPM1* LoF and reproduces in an independent cohort

Applying our SVM classifier to GSP #30 identified 27 phenotype-positive samples, 0.28% of TCGA, of which 15 carried a detectable *YLPM1* loss-of-function mutation. Four cohorts contained three or more phenotype-positive samples: KIRC (9; 1.8%), BRCA (4; 0.4%), SKCM (3; 0.6%), and LGG (3; 0.6%). KIRC was significantly over-represented (p = 4.9 × 10^-6^, one-sided Fisher’s exact test), corroborating the renal enrichment among top-loading samples described above. TCGA contains no GIST or MDS samples, the two settings in which *YLPM1* inactivation is an established driver. The renal enrichment raises the possibility that *YLPM1* loss is also selected in clear cell renal cell carcinoma.

Interestingly, many samples with detectable *YLPM1* LoF mutations lacked the splicing phenotype. We found that these retained near wild-type *YLPM1* expression, whereas phenotype-positive samples showed greatly reduced *YLPM1* expression (**Supplementary Fig. 18**). Conversely, most high–GSP #30 samples without detectable loss-of-function mutations expressed *YLPM1* below their cohort mean (**Supplementary Fig. 18a**). Strikingly, of the top 13 samples on GSP #30, two samples had two or more distinct *YLPM1* LoF mutations, and the remaining 11 had loss of heterozygosity (LoH) at the *YLPM1* locus **(Supplementary Fig. 19)**, suggesting a requirement for biallelic LoF to show the splicing phenotype. This is consistent with a phenotype driven by loss of *YLPM1* product rather than a gain of function by a truncated protein. Other phenotype-positive samples may have undetectable subclonal deletions and/or *YLPM1* LoF mutations. Even among intermediate samples not called phenotype-positive, the 25 closest to the decision boundary expressed *YLPM1* below other samples (p = 7.8 × 10^-4^, two-sided Wilcoxon rank-sum test, **Supplementary Fig. 18c**), and showed enrichment for LoH at the *YLPM1* locus (p = 6.4 × 10^-3^, one-sided Fisher’s exact test; **Supplementary Fig. 19)**, suggesting that the classifier is again conservative.

To test whether *YLPM1* loss reproduces the GSP #30-phenotype outside TCGA, we processed RNA-seq from 14 GIST tumors and 3 matched normals^44^. Clustering on the top differentially spliced junctions from GSP #30 (alt 5’ and 3’ss, ΔPSI > 5%, fold-change > 2.5, 20v60) separated the tumors cleanly by *YLPM1* mutation status: *YLPM1*-mutant GISTs upregulated nearly all of these junctions, while *YLPM1*-wild-type GISTs and matched normals showed uniformly low usage (**Fig. 4f**). Notably, all of these *YLPM1*-mutant samples also had a shallow deletion at the *YLPM1* locus in Xie et al.’s copy number calls. This independent recapitulation in a different tumor type confirms that *YLPM1* loss produces a specific, reproducible splicing phenotype, and to our knowledge provides the first link between *YLPM1* inactivation and splicing dysregulation.

## Discussion

Efforts to find drivers of aberrant splicing have generally taken one of two approaches, either stratifying samples by mutation status in a factor already suspected of affecting splicing, such as SF3B1, or searching for locus-variant associations, such as *trans*-splicing-QTL (sQTL) mapping. Each approach is limited in what it can find: the first identifies only pre-nominated splice-disrupting factors; the second, only distinct variants whose effect on individual splicing events is large enough to call. Quetzal reverses the order. It first identifies splicing programs shared across samples—within each gene, then across genes—and only then asks whether those patterns correlate with mutations in particular genes. Because a program is defined by its coordination across samples rather than by its magnitude in any one sample or locus, shared effects, regardless of cause, become detectable as cohort size grows.

This approach is particularly well suited to cohorts as heterogeneous as TCGA. When the phenotypes are resolved first, the data reduce to a small number of interpretable axes on which mutation effects separate from the cancer-type and assay variation that dominates such cohorts. This allowed us to map a recurrent aberrant acceptor pattern to mutations at the C* interface, which conventional approaches had missed. The associated mutations in *NKAP*, *PRPF8*, *FAM50A* and *SLU7* are each rare and dispersed across multiple residues, which sQTL studies would miss. YLPM1 has not previously been found to play a role in splicing, and no survey that began from a list of candidate splicing factors would have nominated it. Moreover, the associated splicing phenotype appears to require bi-allelic loss of function—a dependency that emerged only because we resolved the splicing phenotype first and sought its explanation second. Together, these two Quetzal-identified splicing programs expand the catalog of splice-disrupting cancer mutations and reveal recurrence at levels that canonical analyses miss: a protein interface shared across multiple genes, and bi-allelic loss of a single gene.

Beyond cancer, the *NKAP* variants we identify as splice-disrupting include p.R330C and p.R330H, two substitutions that cause NKAP-related syndrome^58,59^, a neurodevelopmental disorder for which no mechanism has been established and whose other causal mutations also lie in the C-terminal region of NKAP (**Supplementary Note 2**). Since spliceosome dysfunction is a known cause of neurodevelopmental disorders^60–62^, our results from cancer samples point to a candidate mechanism for NKAP-related syndrome.

Defining tumors by splicing phenotype rather than by genotype may also be advantageous clinically. Quetzal detects *SF3B1-*hotspot-like splicing in tumors that mutation annotation misses, including p.R549C carriers and samples with no annotated splicing-factor mutation. These missed tumors may still share the therapeutic opportunities of splicing-factor-mutant tumors, which carry synthetic lethal vulnerabilities and whose transcriptome-wide cryptic splice sites can generate neo-junctions whose peptides are immunogenic^11,12^. Both strategies currently target a population defined by mutation, yet the population is larger than its mutation frequency implies.

Quetzal has several limitations. The genome-wide splicing programs we infer are correlative and mutation status itself can be correlated with tissue and with technical factors. A GSP–covariate association is therefore a hypothesis rather than a driver assignment. For example, the *IDH1* and *SPOP* programs did not survive our follow-up analyses. Additional evidence, such as external replication of the *YLPM1* LoF phenotype in GISTs and the spatial convergence of C* spliceosomal mutations, may be necessary to confirm that Quetzal-derived associations are mutation-driven. Quetzal also operates on junctions, so it cannot see disruption that produces no junction reads, though the *YLPM1* program shows that intron retention is recoverable through its covariation with cryptic junctions.

These limitations notwithstanding, Quetzal can uncover splicing programs in many contexts. It is annotation-free and scales to tens of thousands of samples, and can be run on the Cancer Cell Line Encyclopedia (CCLE), on rare-disease cohorts such as GREGoR, and on population biobanks inside and outside cancer, where we expect phenotype-first discovery to continue returning programs that hypothesis-driven analyses leave hidden.

## Methods

### Generation of gene-level junction count tables

We queried gene-level junction tables across TCGA and GTEx from Snaptron (https://github.com/ChristopherWilks/Snaptron-experiments) using the following command format:

Snaptron/Snaptron-experiments/qs --region "gene_name" --datasrc tcgav2/gtexv2

To build gene-level junction tables for input to Quetzal, we downloaded all protein-coding gene names, according to HGNC (accessed on 01/23/2025). All gene names in the first column of the following file were queried from Snaptron: https://github.com/qhauck16/Quetzal/blob/main/data/hugo_all_pc_genes.tsv

### Gene level processing with Quetzal

We utilized Quetzal v0.1.1 for this manuscript. Quetzal takes as input Snaptron-formatted gene-level junction tables. Any junctions appearing in ten or fewer samples across TCGA are removed (100 or fewer for gene-level processing prior to GSP generation), along with any junctions using a splice site over 2000 bp upstream or downstream from the outermost annotated transcript coordinates for that gene in GENCODE (v46). Junctions are then clustered based upon overlapping 3’ and 5’ splice sites to form intron clusters, and any samples averaging less than 5 reads across these clusters are not processed for a given gene.

### Calculation of junction PSI for TCGA and GTEx samples

A random selection of 10 tumor samples from each TCGA cohort (330 total) were processed into regtools junction format from Snaptron junctions. Core intron clusters were formed using LeafCutter2^63^ with the following command:

python leafcutter2.py -j junc_files.txt -m 330 -C -o reg --minreadstd 0 -A gencode.v46.annotation.gtf -L -T

Lowly used introns from Snaptron not included in these clusters were added to the core clusters if they matched either a 3’ or 5’ splice site in these clusters. PSI for GTEx samples was calculated using the same junction clusters defined by the 330 TCGA samples. For each junction j belonging to intron cluster c, sample-by-sample junction PSI was calculated by the following formula:

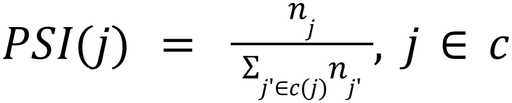

### Poisson NMF

Quetzal implements Poisson NMF using fastTopics (version 0.6.192), which requires *k* (the number of topics to fit) to be specified a priori. In Quetzal v0.1, *k* is selected automatically via principal component analysis of the processed junction count table (normalized by each sample’s junction counts for that gene): *k* is set to the largest number of principal components that do not exceed a user-specified fraction of variance, with a floor of 2. For gene-level analyses, we use a variance-explained cutoff of 99% and cap *k* at 10. For genome-wide analyses, we use a variance-explained cutoff of 99.99% and cap *k* at 32.

### Quetzal benchmarking

To generate a set of differentially spliced junctions we ran LeafCutter clustering and differential splicing pairwise between all comparisons of 20 randomly selected tumor samples from KICH, LUAD and TGCT. LeafCutter clustering was performed using the following command:

python leafcutter_cluster_regtools.py -j juncfiles.txt -m 50 -l 500000

We tested whether Quetzal recovers the cohort-level differential splicing signals identified by LeafCutter. A junction was deemed differentially spliced if it lay within an intron cluster with Benjamini–Hochberg-adjusted cluster significance p_adj < 0.05 and an absolute ΔPSI > 0.1; the sign of ΔPSI defined the "expected" cohort (the one in which leafcutter PSI was higher). Any LeafCutter junction that was not in the gene-level junction count tables from Snaptron was excluded.

For each such junction, we examined Quetzal’s gene-level NMF decomposition and identified the subset of factors in which the junction’s intensity was at least half of the maximum loading across the gene’s junctions on that factor — i.e., it ranked within a factor of two of the top-loading junction. For each qualifying factor we computed the mean sample loading per cohort, and summed these per-factor cohort means to obtain a per-cohort score for the junction. A junction was scored as recovered if the cohort with the larger summed score matched the expected cohort and was at least 1.5 fold greater (varying thresholds shown in **Supplementary Fig. 2**), and as unrecovered otherwise — including when no factor met the within-two-fold threshold. We repeated this procedure with a set of junctions matched to the LeafCutter differentially-spliced junctions by PSI and RPM across TCGA as control junctions.

### Identification of unique junctions using GoM DE

To identify unique junctions from poisson NMF junction groups, we applied GoM DE using the de_analysis command from fastTopics, using default options. We considered all junctions with a score of at least 0.01 in the multinomial topic model fit that also had an s-value^64^ < 0.05 and a log-fold-change > 2 as unique junctions for a given junction group.

### Genome-wide search for cancer-type specific splicing

To prioritize junction groups likely to represent cancer-type-specific splicing, we restricted attention to factors whose mean sample loading was below 0.05 across all TCGA tumor samples, following conversion of the Poisson-NMF fit to a multinomial topic model. For each such factor and each TCGA project, we tested whether per-sample factor loadings were elevated in that cohort relative to the rest of TCGA using a separate ordinary least squares linear model fit with R’s lm(). Each model regressed the sample loading on the factor under test against the cohort indicator, together with the following sample-level technical and demographic covariates: donor sex, sequencing platform, formalin fixation status, percent C and percent G in mapped reads, total number of junctions identified per sample, average junction read coverage per sample, mean mapped read length, and TCGA sequencing plate.

Covariates were drawn from a single standardized table prepared once across all TCGA samples, in which numeric covariates were z-score standardized using means and standard deviations computed from the observed values. No imputation was performed; samples missing any covariate value were excluded prior to testing (complete-case filtering). RNA integrity number (RIN) was omitted because its missingness was collinear with cohort membership. Cohorts left with fewer than 30 samples after this filtering, and covariate columns left constant across the remaining samples, were excluded prior to fitting; the design matrix was then reduced to full column rank by QR decomposition to drop linearly dependent columns. A factor was called cohort-associated when its cohort-indicator coefficient was positive and its Wald *p*-value satisfied a Bonferroni family-wise threshold of 0.05 divided by the product of the number of genes with a successful Poisson-NMF fit, the per-gene factor cap (10), and the number of TCGA cohorts tested (33).

For each cohort-associated factor, we further required at least one unique junction to display elevated PSI in the associated TCGA cohort relative to the developmentally matched GTEx tissue (e.g., LIHC paired to GTEx LIVER; both renal-tubule TCGA cohorts paired to GTEx KIDNEY). Candidate junctions on the factor were drawn from the GoM DE results described above. For each candidate, the number of reads supporting that junction was modeled against the total reads in its enclosing intron cluster using a beta-binomial generalized linear model conditioned on study (TCGA vs. GTEx) and a single shared overdispersion parameter (aod::betabin, with random = ∼ 1). A factor was reported as a tumor-specific splicing program for its associated cohort when it contained at least one junction with a positive TCGA-vs-GTEx coefficient and a Bonferroni-adjusted Wald *p*-value below 0.05.

The ForwardSpliceJunctionClassifier.py script from LeafCutter2-v1.0.0 (https://github.com/leafcutter2/leafcutter2) was used to assign protein-coding potential to Snaptron junctions.

### Generation of GSPs

Gene-level results following the aforementioned cutoffs for variance and *k* were filtered for genes for which at least 80% of samples passed the expression cutoff. All gene-level poisson NMF factors with a Snaptron-flagged unannotated junction with a score at least half of the maximum junction’s score across the gene’s junctions on that junction group were kept. Newer GENCODE releases (e.g. v50) annotate substantially more transcripts than those used to create Snaptron’s annotation flag, so an equivalent filter applied to a current release would be better defined relative to MANE Select transcripts.

Prior to running flashier across these results, samples with high levels of unproductive junctions genome-wide (proxy for compromised NMD), low GC-content, low total junction count, low RIN-score, low average RNA-seq quality score or high levels of multi-mapping reads were removed (7.6% of TCGA tumor samples).

After removal of these samples, missing sample scores were imputed using softImpute version 1.4.1 and each gene-level junction group (column) was z-score scaled across samples. Flashier (version 1.0.58) was run with the following parameters: ebnm_fn = list(ebnm_point_exponential, ebnm_point_laplace), var_type = 2, backfit = FALSE.

### GSP differential splicing validation and characterization

RNA-seq BAM files were downloaded from the Genomic Data Commons for the top 50 TCGA samples by flashier loading on each of GSP #10 (*SF3B1*), GSP #13 (*NKAP*) and GSP #30 (*YLPM1*), where available. A pool of candidate control samples was downloaded in parallel. For each GSP, it was drawn from samples with a loading below 10^-4^ on that GSP that were not among its top 50 cases. It was sized per TCGA cohort to support 1:3 case-to-control matching for the largest planned comparison, with additional margin.

For each GSP, three LeafCutter comparisons were performed, contrasting the top 10, 20 and 30 samples by GSP loading against three times as many matched controls (**Supplementary Table 4)**. Eligible controls were all downloaded samples with a loading below 10^-4^ on the GSP under test. Controls were selected with the MatchIt R package version 4.5.5 by 1:3 nearest-neighbour matching on mean read length and FFPE status, with exact matching on TCGA cohort. To keep enough cohort-matched controls, the number of test samples drawn from each cohort was capped at one quarter of that cohort’s eligible controls. Test sets were then backfilled with the next-highest-loading samples from other cohorts (e.g. UVM contains too many *SF3B1*-mutant samples to support 1:3 matching). For each GSP LeafCutter comparison, a control-only run using matched-size cohorts of controls was also run. A GSP #30 run of just the top 6 samples vs. 18 controls was also run for usage in the SVM method.

Splice junctions were extracted from each BAM with regtools junctions extract -a 8 -m 50 -M 500000 -s XS. Intron clustering was performed with leafcutter_cluster_regtools.py using -m 5 -l 500000 -p 0.0001, followed by LeafCutter differential splicing analysis (leafcutter_ds). Junctions were considered differentially spliced if their cluster’s Benjamini–Hochberg-adjusted p-value was ≤ 0.05.

### Statistical analysis of mutation enrichment on GSPs

We used two complementary tests to identify GSP-mutation relationships. We identified the union of TCGA mutation calls from the PanCanAtlas and the Genomic Data Commons, downloaded using cbioportalR version 1.1.0. A sample was scored as mutated for a gene if it carried at least one call in that gene with AlphaMissense pathogenicity > 0.9 or a non-missense annotation (frameshift, stop-gained, splice-site/region, indels, and missense variants without an AlphaMissense score). Hypermutated samples—samples with over 500 genes with passing mutations—were excluded. On the remaining non-singleton GSPs among the top 50 factors, we (i) fit a linear model regressing per-sample factor loadings on each gene’s binary mutation status, restricted to genes mutated in 10–1000 samples and controlling for biological and technical covariates and (ii) performed one-sided Cochran–Mantel–Haenszel (CMH) tests stratified by TCGA cohort for enrichment of the same gene-mutation set in the top 25 samples on each GSP, so that mutation–cohort associations independent of splicing did not drive apparent enrichments. P-values were adjusted using bonferroni correction. Only gene-GSP pairs with at least 3 mutants in the top 25 loaded samples on that GSP were plotted in Fig. 2d. For GSP #13, we applied an additional CMH test on the top 50 samples excluding *NKAP* mutants.

### Additional mutation calling

Where available, we downloaded paired tumor–normal WXS and/or RNA-seq BAM files for all samples with a loading > 0.01 on GSP #10, #13 or #30. For each GSP we also downloaded an equal number of control samples with a loading < 10^-4^ on that GSP, drawn at random within each TCGA cohort to match the cohort composition of the cases. Cases and controls already carrying a known driver of the GSP’s splicing phenotype were excluded:

- GSP #13: variants in *NKAP*, *PRPF8*, *FAM50A* or *SLU7*.
- GSP #30: variants in *YLPM1*.
- GSP #10: *SUGP1* mutations, *SF3B1* hotspot mutations, other *SF3B1* mutations at residues 620–800, and *SF3B1* p.R549C.

On paired tumor-normal wxs, we ran Mutect2 version 4.6.2.0 with the following parameters over the relevant genomic regions for each GSP: --initial-tumor-lod 0 --tumor-lod-to-emit 0 --active-probability-threshold 0.001 --max-reads-per-alignment-start 0 --disable-adaptive-pruning true --pruning-lod-threshold -100. We deliberately used permissive parameters to ensure all regions were searched for mutations. This was followed by FilterMutectCalls using default parameters. Variants were kept if they were flagged as either "PASS" or "multiallelic".

On RNA-seq bam files we ran bcftools version 1.23.1 mpileup over the same genomic regions as the Mutect2 calls with the following parameters: -Q 20 -q 20.

We used Variant Effect Predictor (VEP)^65^ version 115.2 to annotate these variant calls. Variants were kept if they had a read depth > 10 and an alternate-allele frequency > 10% in the dataset in which they were identified and VEP annotated their impact as MODERATE or HIGH and, for missense variants, if their AlphaMissense score was greater than 0.9.

### Processing of GIST data

We downloaded RNA-seq fastq files from a set of three matched tumor-normal RNA-seq GIST samples and additional tumor samples (both *YLPM1*-mutant and wild-type) from the China National Center for Bioinformation using accession code HRA005970. We ran fastp version 0.24.0 on each file and aligned these files using STAR 2.7.11b to the STAR index used for TCGA obtained from: https://gdc.cancer.gov/about-data/gdc-data-processing/gdc-reference-files. Junctions were extracted using the same regtools command as TCGA samples and mapped to TCGA-defined junction clusters for PSI calculation.

### Analysis of LeafCutter results

Splice types of LeafCutter junctions were defined based upon their splice site coordinates relative to introns from MANE-Select transcripts (MANE v1.4, downloaded from https://ftp.ncbi.nlm.nih.gov/refseq/MANE/MANE_human/release_1.4/MANE.GRCh38.v1.4.summary.txt.gz).

Splice site scores were calculated using Maxentscan version 0_2004.04.21 downloaded from bioconda.

Branchpoints and branchpoint scores were obtained from Cola-seq^48^ and were assigned to canonical introns by choosing the closest branchpoint within 100 nt upstream from the 3’ss, if present.

### Method for estimating GSP phenotype prevalence

Samples with loadings ≥ 0.1 on each GSP were classified as splicing-phenotype-positive (P), and samples with loadings ≤ 10^-4^ as splicing-phenotype-negative (N); samples in between were held out as intermediates. We took the top 500 differentially spliced junctions by ΔPSI from a corresponding LeafCutter comparison (alt-3’ss with FC ≥ 5 for GSP #10, 30v90; alt-3′ss with FC ≥ 5 for GSP #13, 20v60; alt-3′ss / alt-5′ss with FC ≥ 5 for GSP #30, 6v18), logit-transformed the PSI values, and standardized each feature. Appropriate LeafCutter comparisons were chosen to avoid any intermediates contributing to the junction set used to distinguish P from N. We then fit a class-weighted linear SVM (LiblineaR, L2-regularized L2-loss) to separate P from N, iteratively bracketing the regularization parameter until the training false discovery rate (FP / (FP + TP)) matched the integer FP count closest to 10%. The intermediates were projected onto the resulting decision axis, and those with a score > 0 were grouped with the positives to form the final phenotype-positive set for each GSP (**Supplementary Fig. 20**).

### Gene expression data

Gene expression data and bigwig files were downloaded from Recount3 (https://rna.recount.bio/). Gene expression was converted to RPM and z-score scaled cohort-wise.

### C* Spliceosome structure analysis

Accession 8C6J was downloaded from the RCSB Protein Data Bank. Chains for NKAP, PRPF8, SLU7 and FAM50A were isolated, and residues mutated in high–GSP #13 samples were labelled in red.

### Intron characteristic linear model

For each GSP we took the MANE Select introns whose splice site was displaced by an upregulated junction in the corresponding LeafCutter comparison (20v60, ΔPSI > 1%, FC > 2.5): alt 3′ss for GSP #10 (*SF3B1*) and GSP #13 (*NKAP*/*PRPF8*), and alt 3′ss or alt 5′ss for GSP #30 (*YLPM1*). Each mis-spliced intron was matched 1:1 to a background intron by nearest-neighbour Mahalanobis matching on median PSI and median junction RPM across TCGA tumor samples (MatchIt), excluding the mis-spliced introns themselves from the background pool. For every intron we computed GC content, length, MaxEntScan scores of the 5′ss (9-mer) and 3′ss (23-mer), and the distances from the 3′ss to the nearest AG dinucleotide upstream and downstream (within 100 nt). Each intron was assigned the nearest CoLa-seq branchpoint upstream of its 3′ss, with its score and its distance to the 3′ss. Only matched pairs in which both introns had a branchpoint within 100 nt of the 3′ss and all features defined were kept (N = 591, 1,045 and 731 mis-spliced introns for GSPs #10, #13 and #30). We then fit a logistic regression (mis-spliced vs. background) on the standardized features, with intron length log-transformed, and report the coefficients and Wald p-values.

### *YLPM1* copy number analysis

Allele-specific copy number for TCGA tumors came from PanCanAtlas ABSOLUTE calls (TCGA_mastercalls.abs_segtabs.fixed.txt, Genomic Data Commons). A tumor was considered to have loss of heterozygosity at *YLPM1* when the segment spanning the locus had a copy number of zero for one parental homologue, whether from hemizygous deletion or copy-neutral LoH.

## Data availability

All data analyzed in this study are publicly available, except TCGA sequencing reads, which are available under controlled access. TCGA and GTEx splice-junction counts were obtained from Snaptron (tcgav2 and gtexv2 indices; https://snaptron.cs.jhu.edu) and recount3 (https://rna.recount.bio/), from which gene expression tables and bigwig coverage files were also retrieved. Controlled-access TCGA RNA-seq and whole-exome BAM files used for differential splicing validation and additional mutation calling were obtained from the Genomic Data Commons (https://portal.gdc.cancer.gov) under dbGaP accession phs000178. Somatic mutation calls were taken from the GDC and the PanCanAtlas MC3 release using cbioportalR, and allele-specific copy number from the PanCanAtlas ABSOLUTE calls (TCGA_mastercalls.abs_segtabs.fixed.txt), available at https://gdc.cancer.gov/about-data/publications/pancanatlas. GIST RNA-seq data were obtained from the China National Center for Bioinformation under accession HRA005970. Annotations used were GENCODE v46, MANE Select v1.4 (https://ftp.ncbi.nlm.nih.gov/refseq/MANE/MANE_human/release_1.4/), COSMIC Cancer Gene Census v102, AlphaMissense pathogenicity scores, and CoLa-seq branchpoint calls. The C* spliceosome structure is available from the PDB under accession 8C6J. Genome-wide splicing programs (their gene-level junction group loadings and per-sample scores) and the differential splicing results underlying Figs. 2–4 are deposited at Zenodo (https://doi.org/10.5281/zenodo.24697112).

## Code availability

Quetzal is available at https://github.com/qhauck16/Quetzal. The analysis scripts and notebooks used to generate the figures are available at https://github.com/qhauck16/quetzal_code.

## Acknowledgements

We thank members of the Li and Stephens labs for discussions and support. We thank F. Naumann for their careful reading of our manuscript and their insightful comments. This work was supported by National Institute of Health grants R35 GM153249 (Y.I.L.), R01 HG011067 (Y.I.L. and J.P.S.), T32GM139782 (Q.H.). Y.I.L. is a Biohub Investigator.

## Contributions

Q.H. developed Quetzal and performed all analyses. M.M. and J.P.S. contributed to analyses. Y.I.L and M.S. contributed methods. Y.I.L. supervised the research. J.Q. and J.W. performed experiments. Q.H., J.W. and Y.I.L. conceived and designed the experiments. Q.H. and Y.I.L. wrote the paper.

---

**Figure S1.**
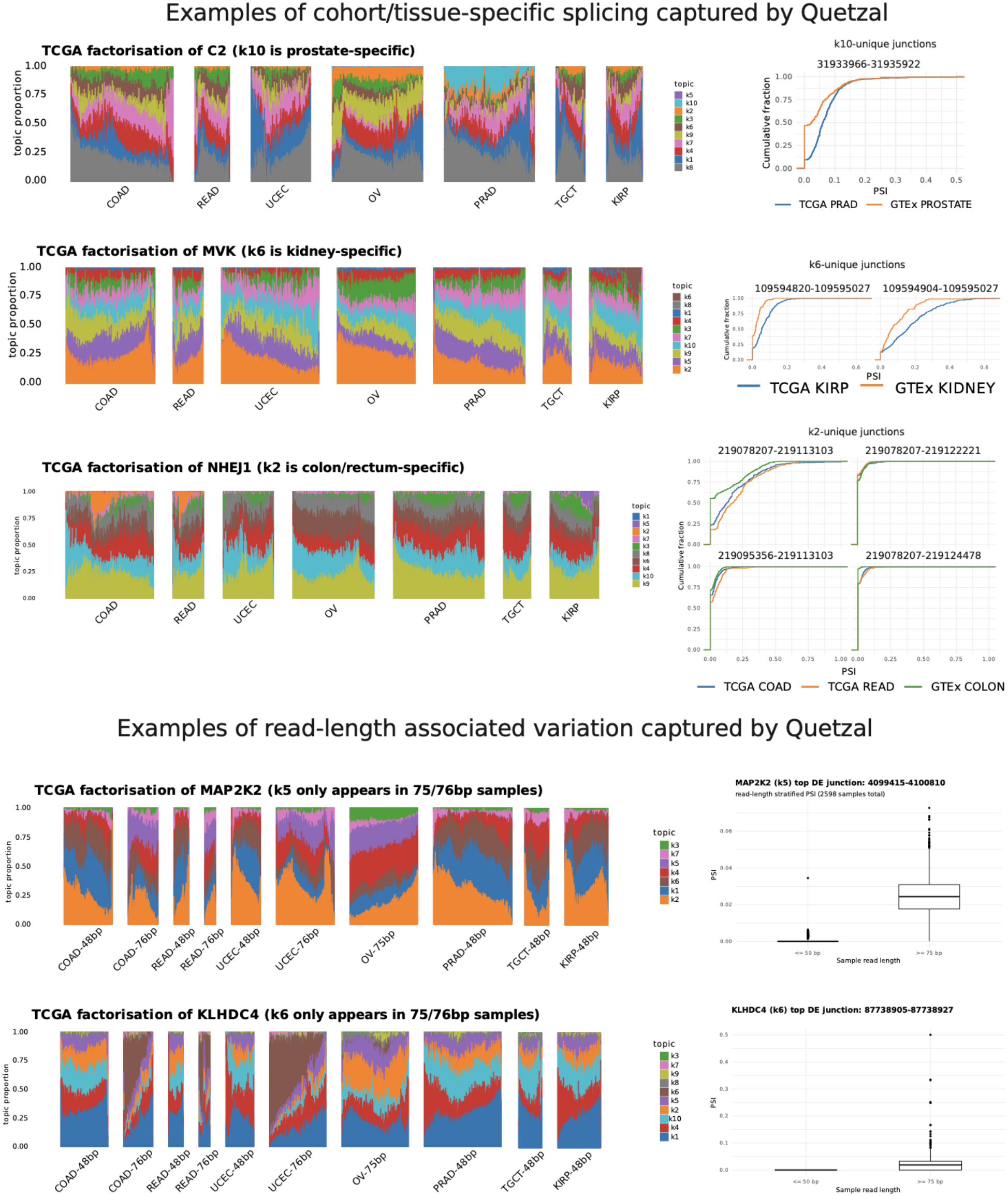
Representative single-gene Quetzal plots. Left: structure plots of selected genes over a subset of TCGA cohorts. Right: for genes with cohort-specific junction groups, empirical CDFs of PSI for the indicated group’s unique junctions in the relevant TCGA cohort(s) and their matched GTEx tissue. For genes with read-length-driven junction groups, boxplots of the top unique junction’s PSI by read length.

**Figure S2.**
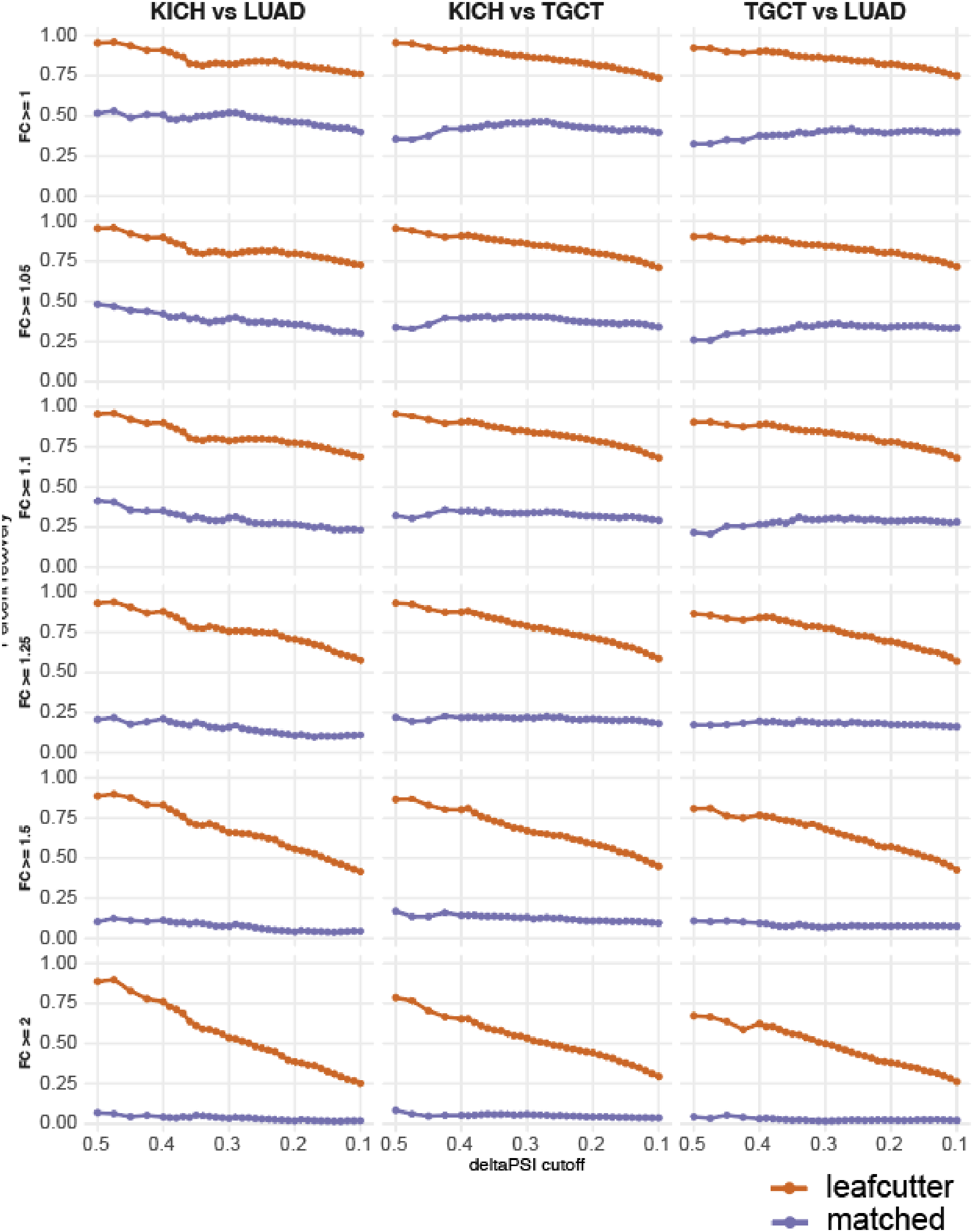
Evaluating Quetzal’s ability to capture differentially spliced junctions. Same as in Fig.1b, over a range of fold-change requirements.

**Figure S3.**
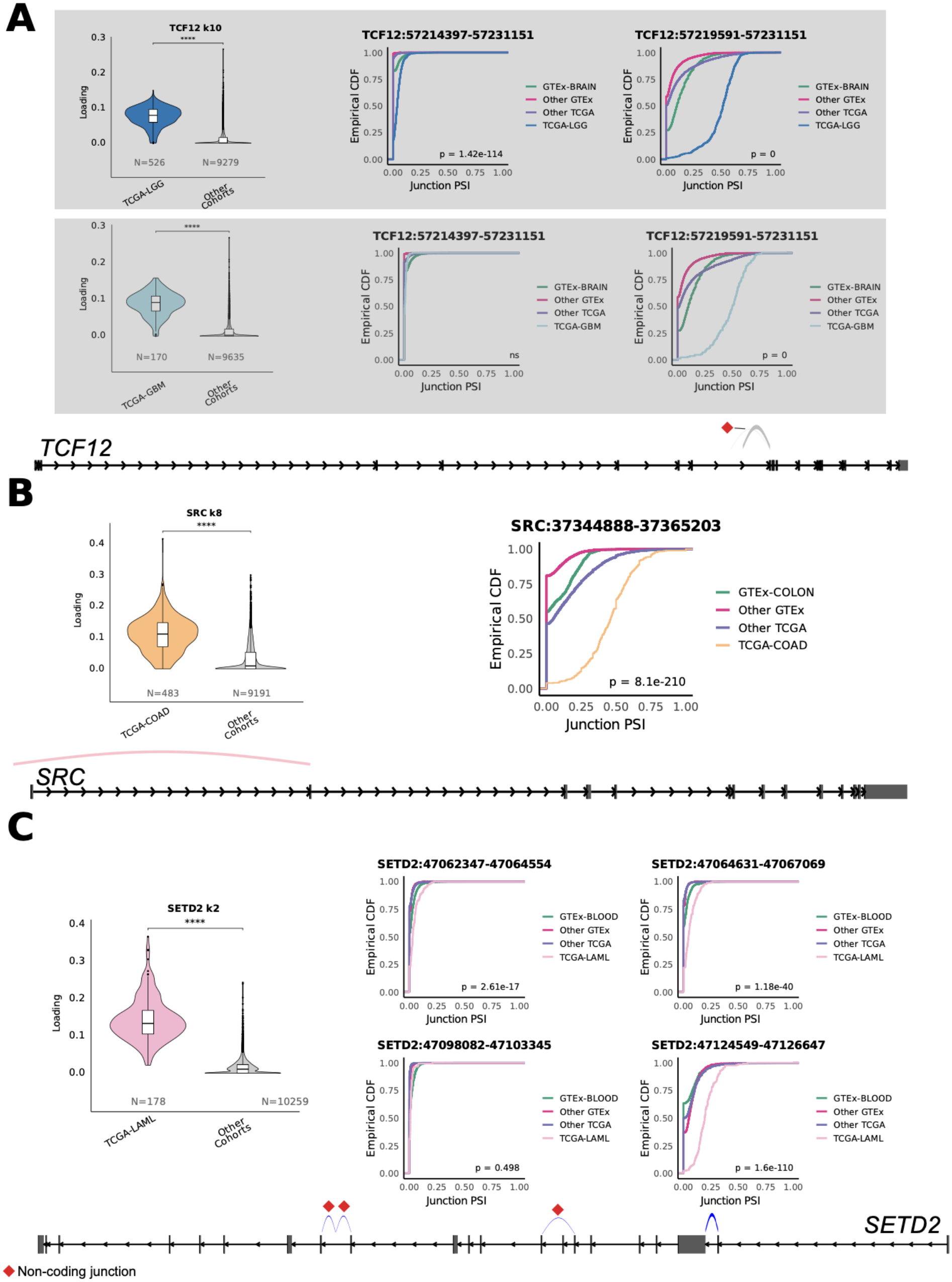
TCGA-cohort specific splicing in cancer-relevant genes. **a,** Upper Left: Violin plots of loadings of poisson NMF factor k10 in *TCF12* shown for GBM and LGG. P-value from two-sided Wilcoxon rank-sum test. Upper Right: empirical CDFs of PSI for each unique junction of TCF12-k10 in GBM and LGG, their matched GTEx tissue, all other TCGA samples and all other GTEx samples. P-values from beta-binomial generalized linear models of the TCGA cohort versus matched GTEx tissue. Bottom: Unique junctions of *TCF12*-k10 plotted over the MANE gene transcript for *TCF12*. **b, c** As in **a,** for *SRC-k8* over COAD and *SETD2*-k2 over LAML, respectively.

**Figure S4.**
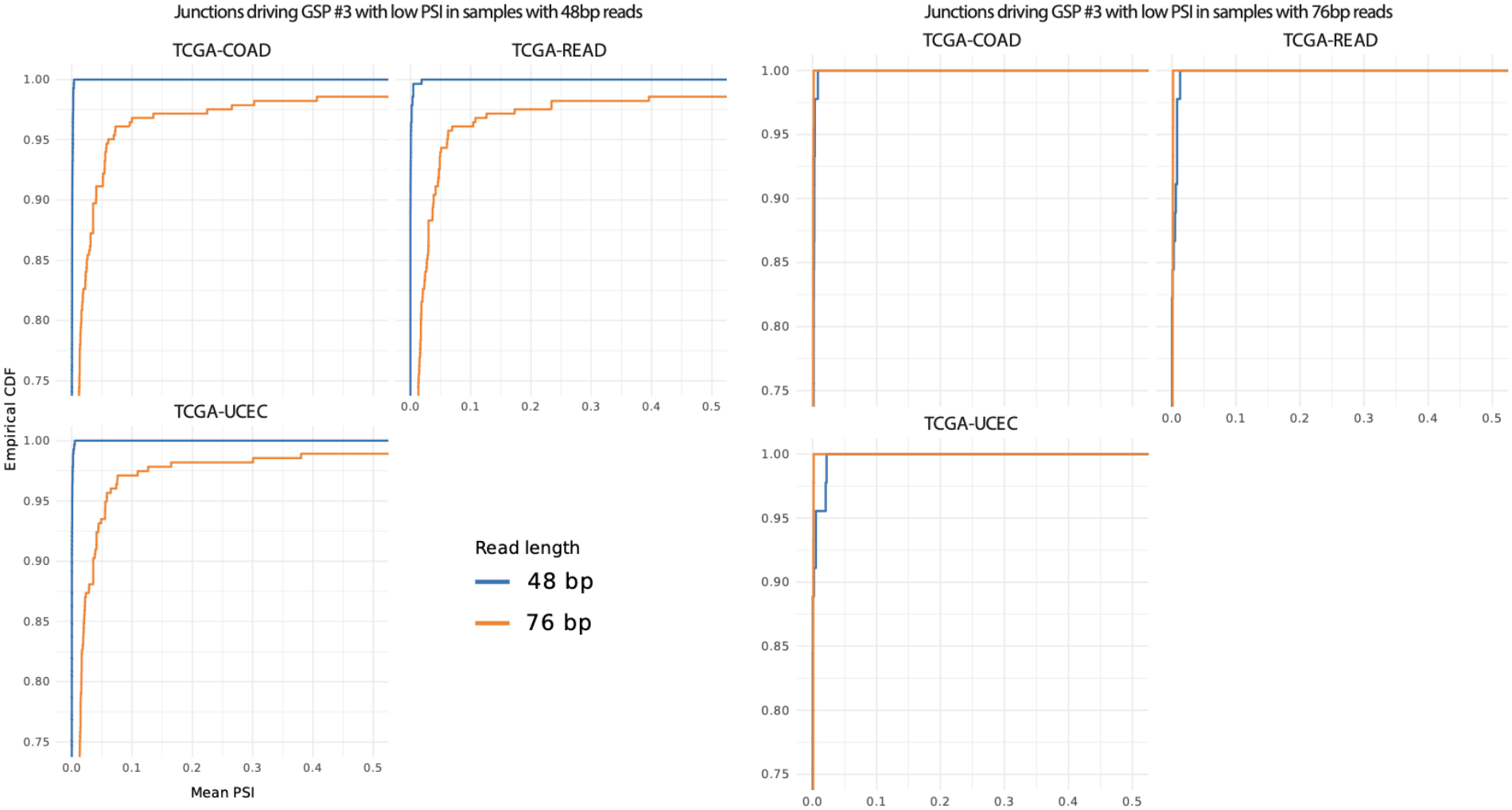
Analysis of junctions driving GSP #3 (Read-length driven GSP). Junction PSI is plotted for the junctions driving GSP #3, based on the top 200 junction groups from GSP #3. A junction was classified as "driving" if its score fell within a factor of two of the top-scoring junction in its single-gene junction group. Left plots show junctions with a mean PSI of ≤0.1% in reads of 50 bp or shorter; right plots show the same for reads of 75 bp or longer. Cohorts shown are those with >50 samples of both read length categories.

**Figure S5.**
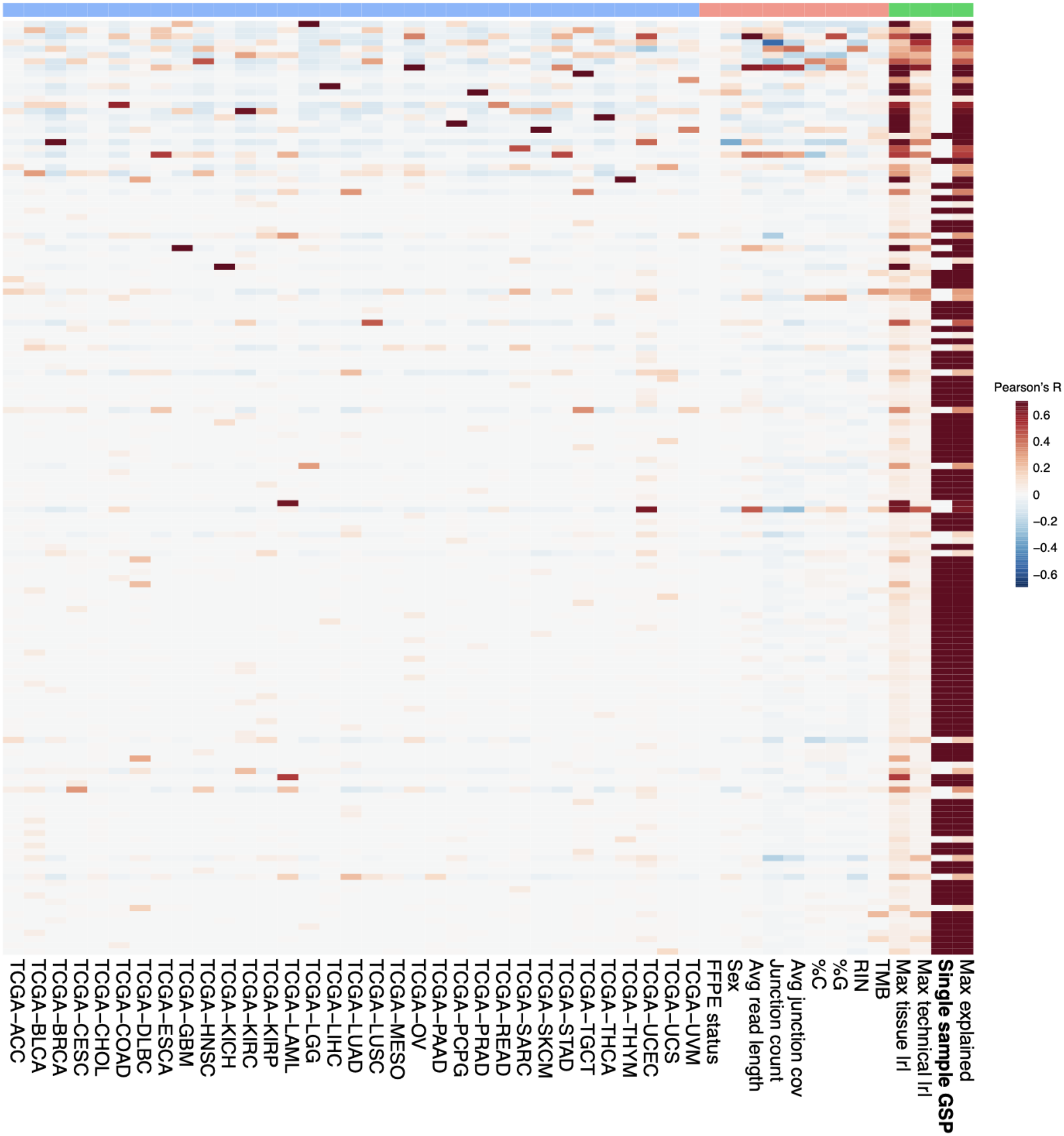
Extended GSP heatmap. Heatmap as in Fig. 2b, extended to 150 GSPs.

**Figure S6.**
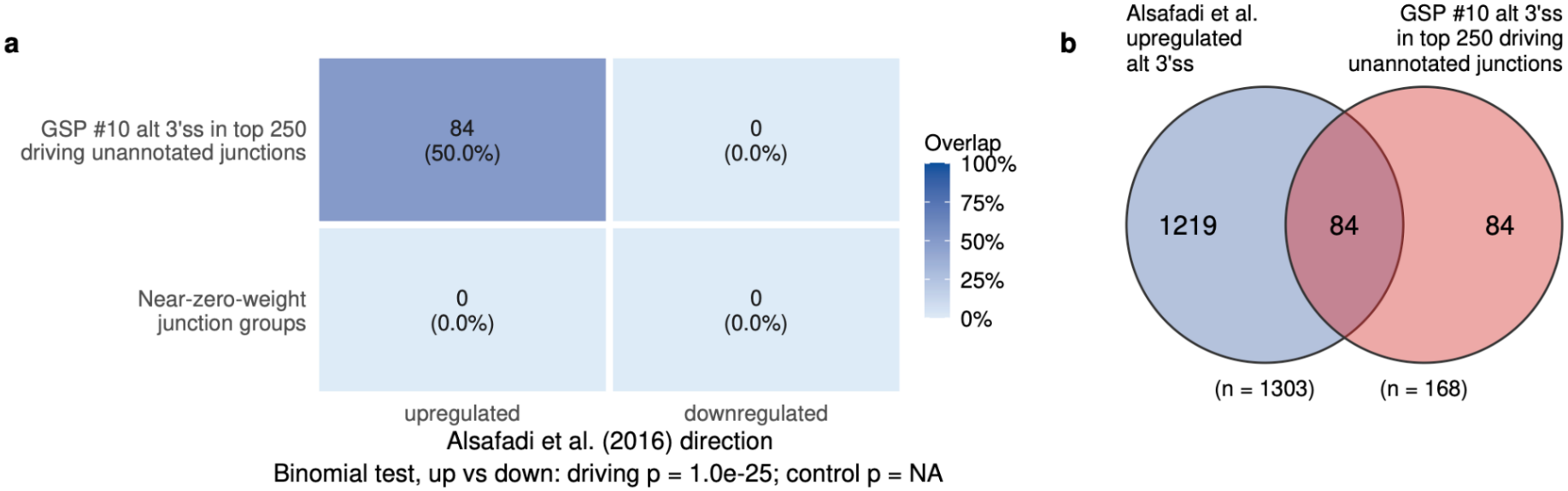
GSP #10 comparison to Alsafadi et al (2016). **a,** Overlap of GSP #10 driving alt 3′ss with junctions upregulated or downregulated in SF3B1-mutant versus SF3B1-wild-type uveal melanoma (Alsafadi et al., 2016) (top row). The driving alt 3′ss are the top unannotated junction of each of the 250 highest-weighted single-gene junction groups on GSP #10. As a control (bottom row), alt 3′ss were taken in the same way from the 250 single-gene junction groups whose weight on GSP #10 is closest to zero, excluding any driving junction. P-values are from two-sided exact binomial tests of upregulated versus downregulated overlaps (p₀ = 0.5), computed separately for each row. The control junctions had no overlaps in either direction, so no p-value is shown for them. **b,** Venn diagram of the overlap between Alsafadi et al.’s significantly upregulated alt 3′ss and the GSP #10 junctions in a.

**Figure S7.**
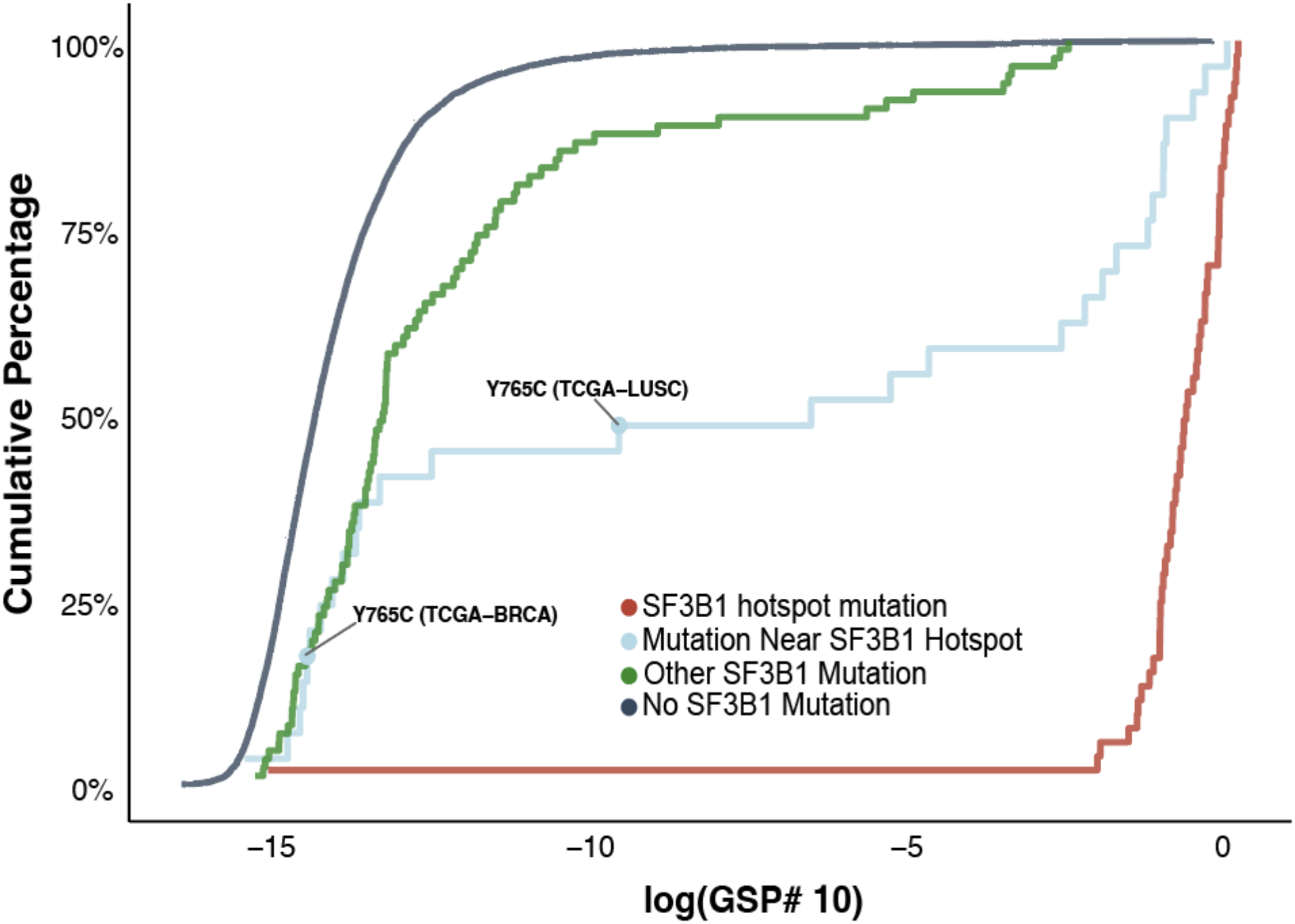
*SF3B1* p.Y765C mutants. Same CDF as in Fig. 2e — the two samples with annotated p.Y765C mutations in the PanCanAtlas and/or the Genomic Data Commons are labelled.

**Figure S8.**
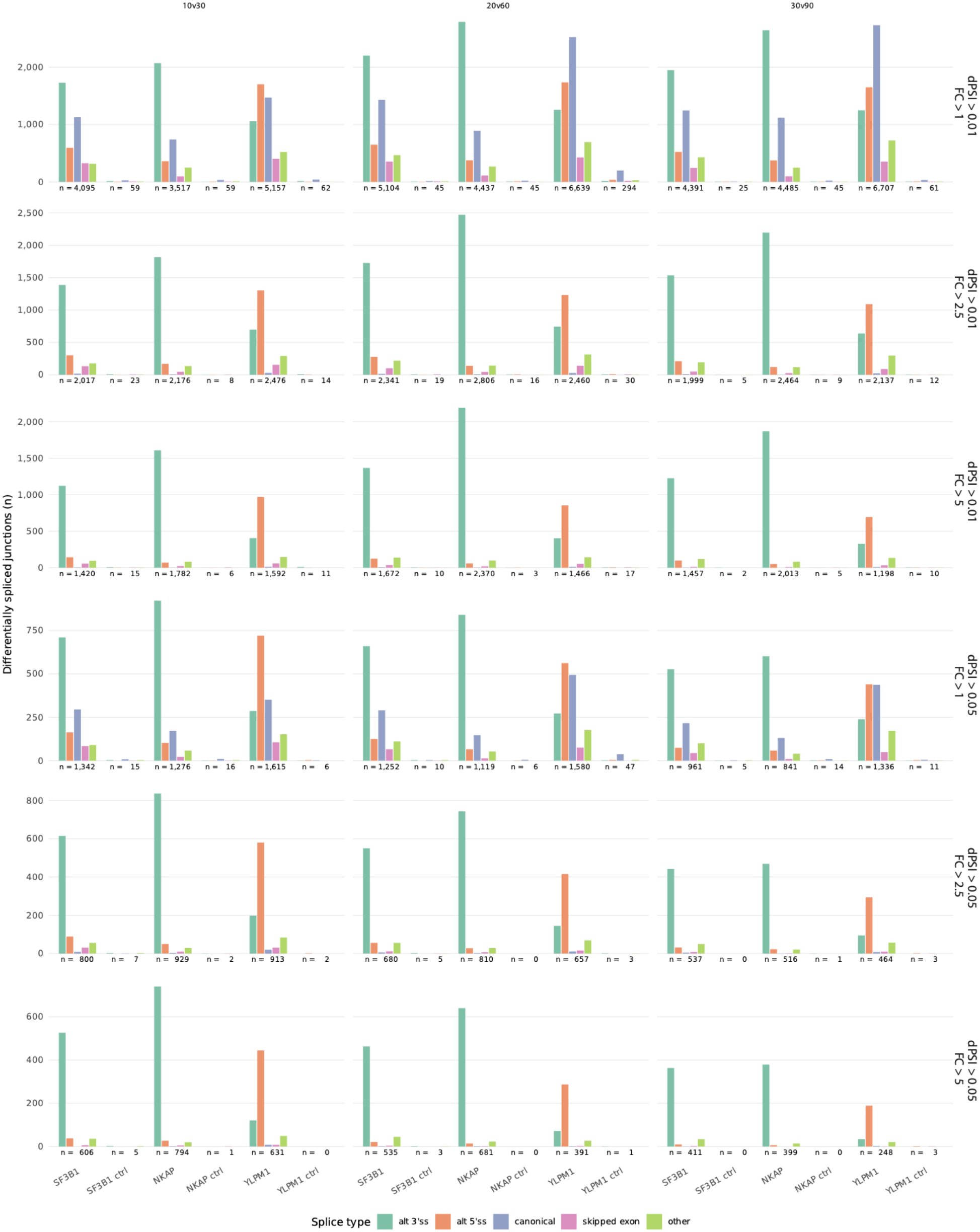
Summary of LeafCutter results. Breakdown of significant upregulated splice events from genes with a MANE select transcript identified by LeafCutter across sample numbers used and various ΔPSI and fold-change thresholds. Results from control LeafCutter runs using the same TCGA cohort proportions (Methods) are shown adjacent to the true runs.

**Figure S9.**
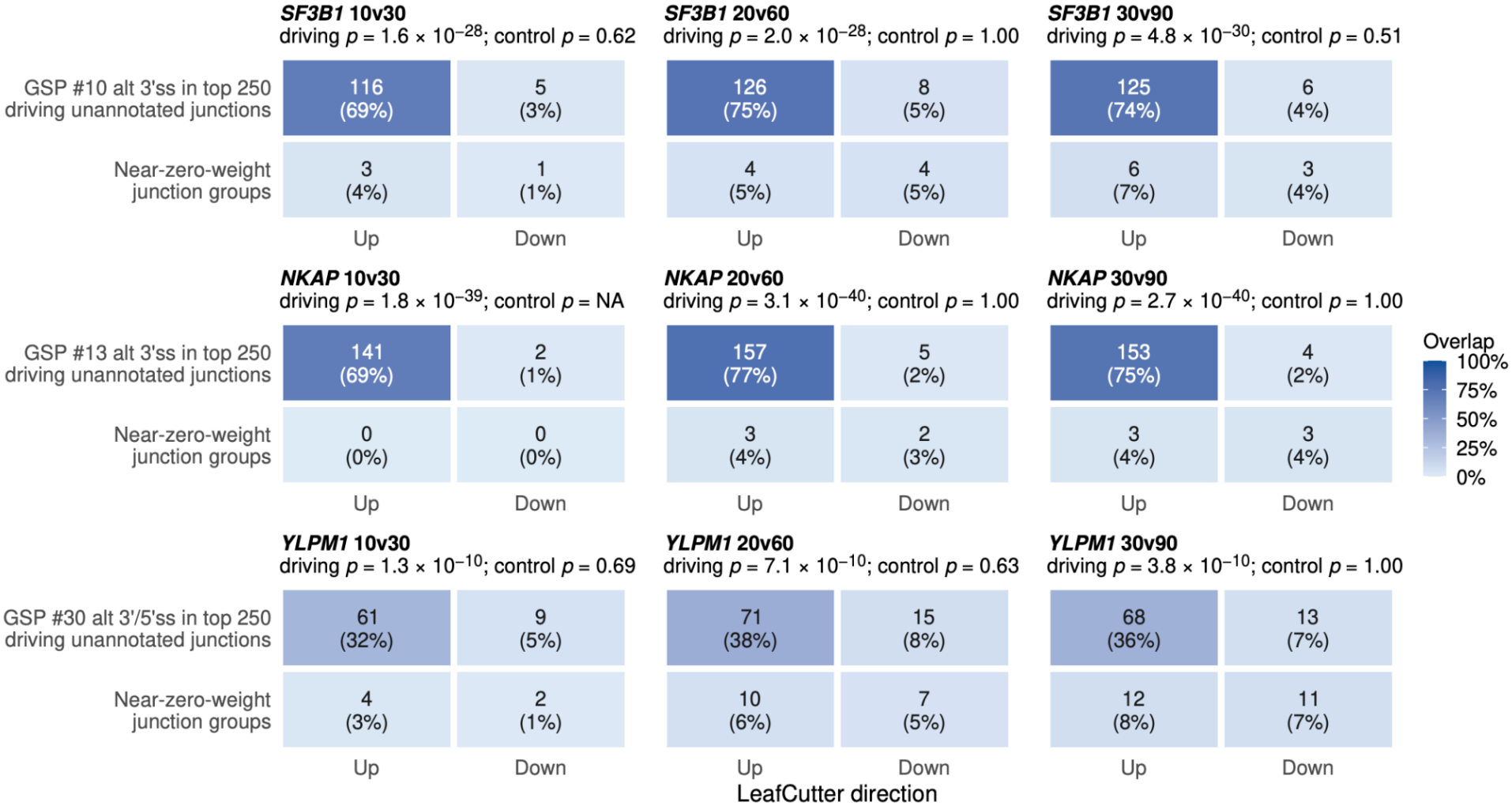
Overlap of splice-factor GSPs and LeafCutter results. Each panel shows how many of a GSP’s driving junctions LeafCutter calls significantly upregulated or downregulated (top row). Driving junctions are alt 3′ss for GSPs #10 and #13, and alt 3′ss and alt 5′ss for GSP #30. For each GSP, they are the top-loaded unannotated junctions of the 250 gene–factor pairs with the largest loading on that GSP. The baseline (bottom row) is the same splice types from the 250 gene–factor pairs whose loading on that GSP is closest to zero, processed identically and excluding any driving junction. Results are faceted by the LeafCutter comparisons from Figure S8. P-values are from two-sided binomial tests of upregulated versus downregulated overlaps (expected proportion 0.5), shown separately for driving and near-zero-weight junctions.

**Figure S10.**
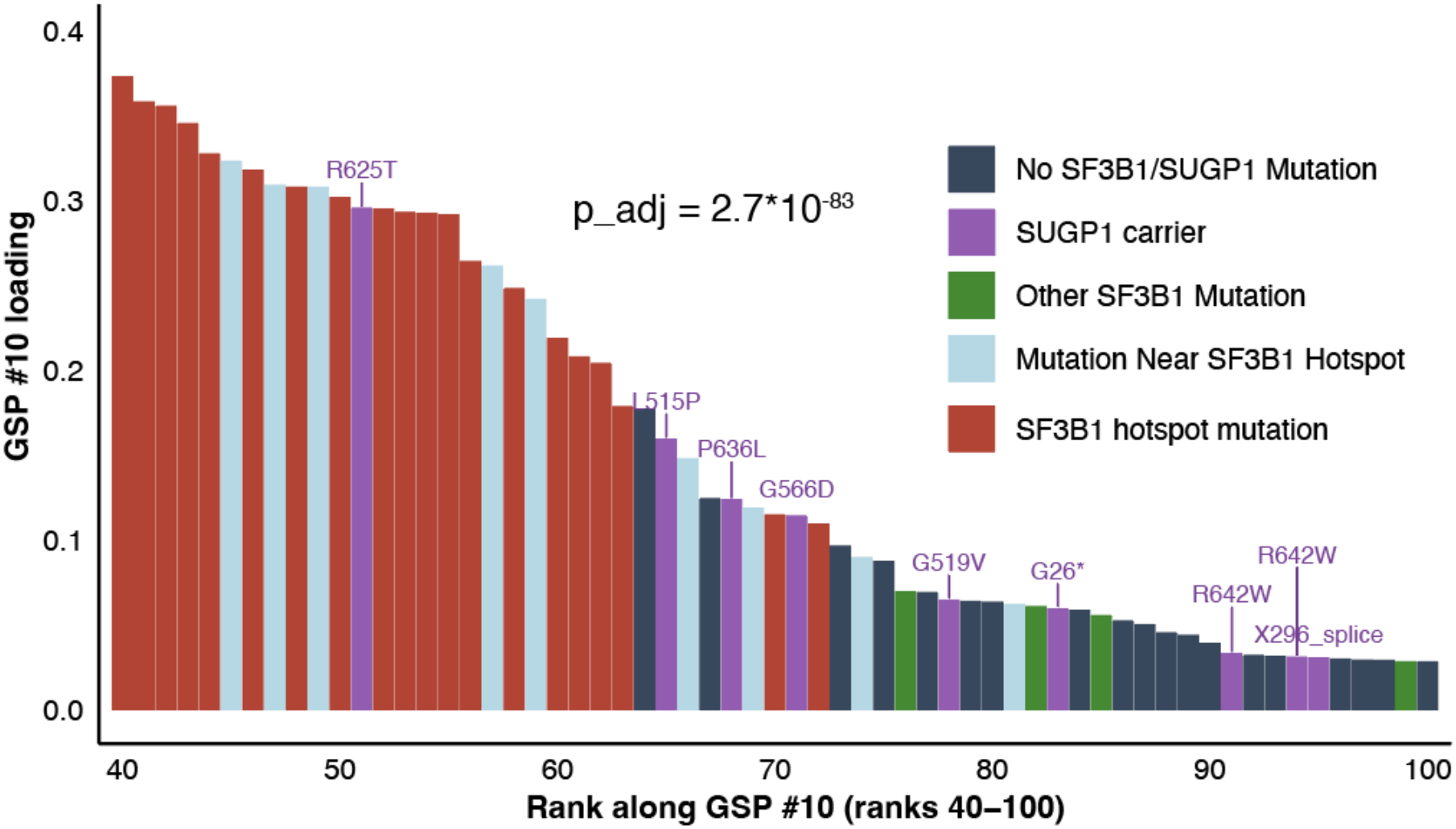
Enrichment of *SUGP1* mutants on GSP #10. Barplot of samples ranking 40-100 on GSP #10, colored by *SF3B1*/*SUGP1* mutation status. P-value from one-sided CMH test for enrichment of mutations in genes in non-SF3B1 mutants in the top 100 samples on GSP #10, adjusted with bonferroni correction.

**Figure S11.**
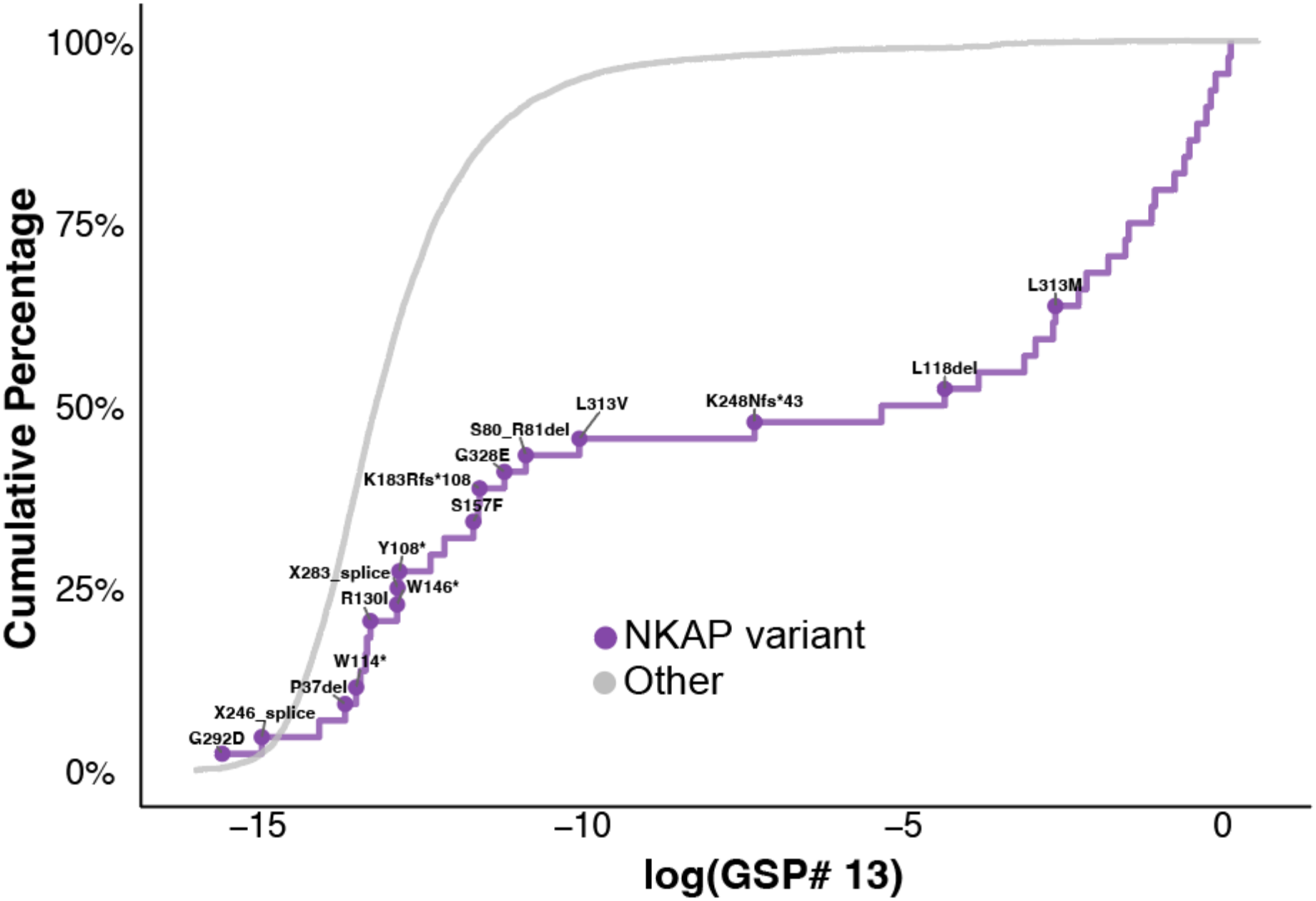
Other *NKAP* Mutants. Empirical CDF as in Figure 3a with all *NKAP*-mutant samples affected at the 329th amino acid position or less labeled.

**Figure S12.**
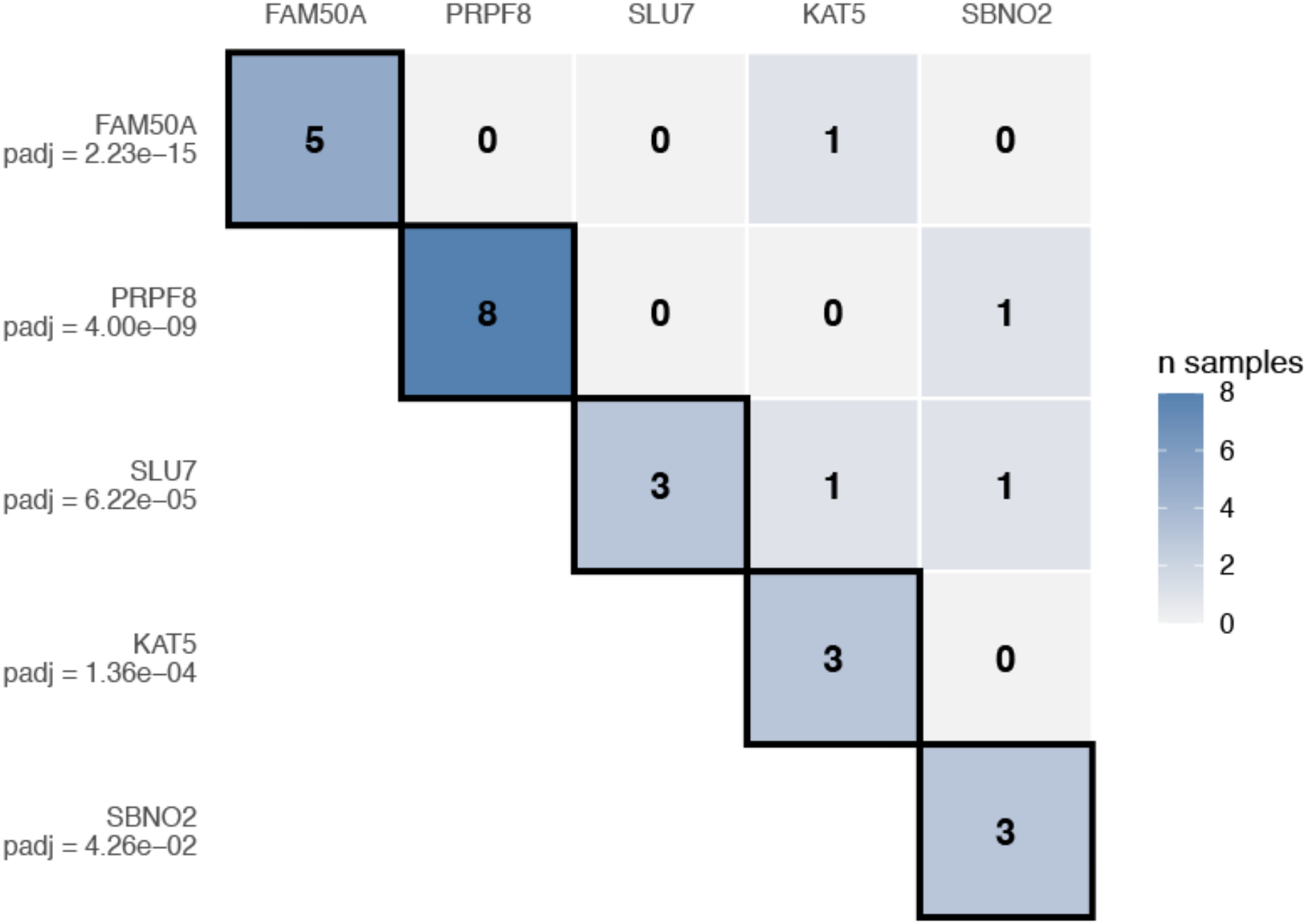
Enrichment of mutations in non-NKAP mutants. Heatmap displaying the co-occurence of annotated mutations in samples in the top 50 on GSP #13 without annotated *NKAP* mutations. Only genes with at least three mutants in these samples were tested. P-values from one-sided CMH tests, adjusted with bonferroni correction. Only significant genes are displayed. The diagonal shows the total number of mutations of that gene found (e.g. there are 3 mutants of *KAT5* in the samples tested, one of them co-occurs with a *FAM50A* mutant and one of them co-occurs with a *SLU7* mutant.)

**Figure S13.**
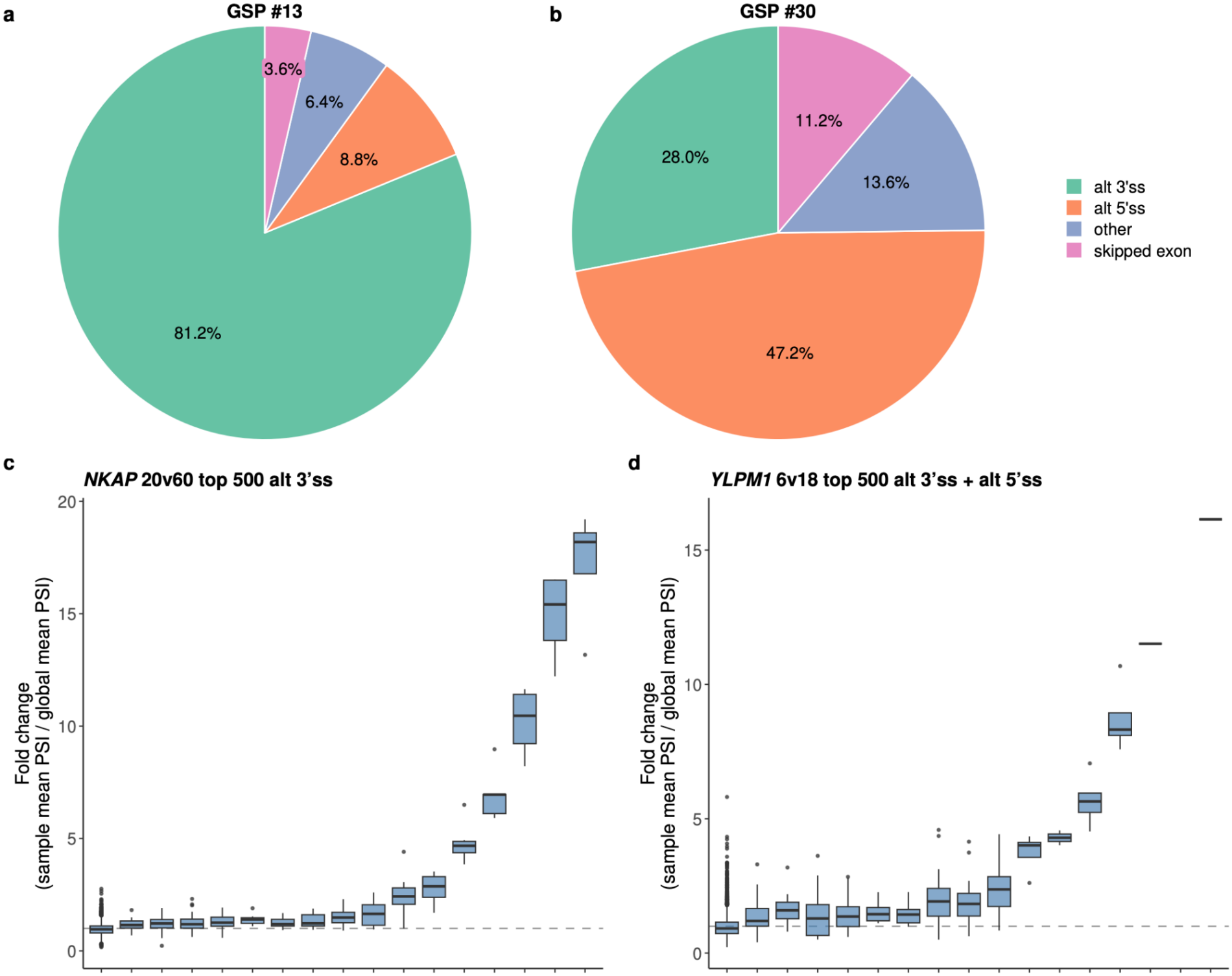
GSP #13 and #30 characterization. **a,** Splice types of the driving unannotated junctions of the 250 top-scoring single-gene junction groups on GSP #13. **b,** As in **a,** for GSP #30. **c,** As in Fig. 2g, for GSP #13, using the top 500 alt 3′ss from LeafCutter results of the top 20 GSP #13 samples versus 60 controls. **d,** As in **c,** for GSP #30, using the top 500 alt 3′ss and alt 5′ss from the 6v18 *YLPM1* comparison (Methods).

**Figure S14.**
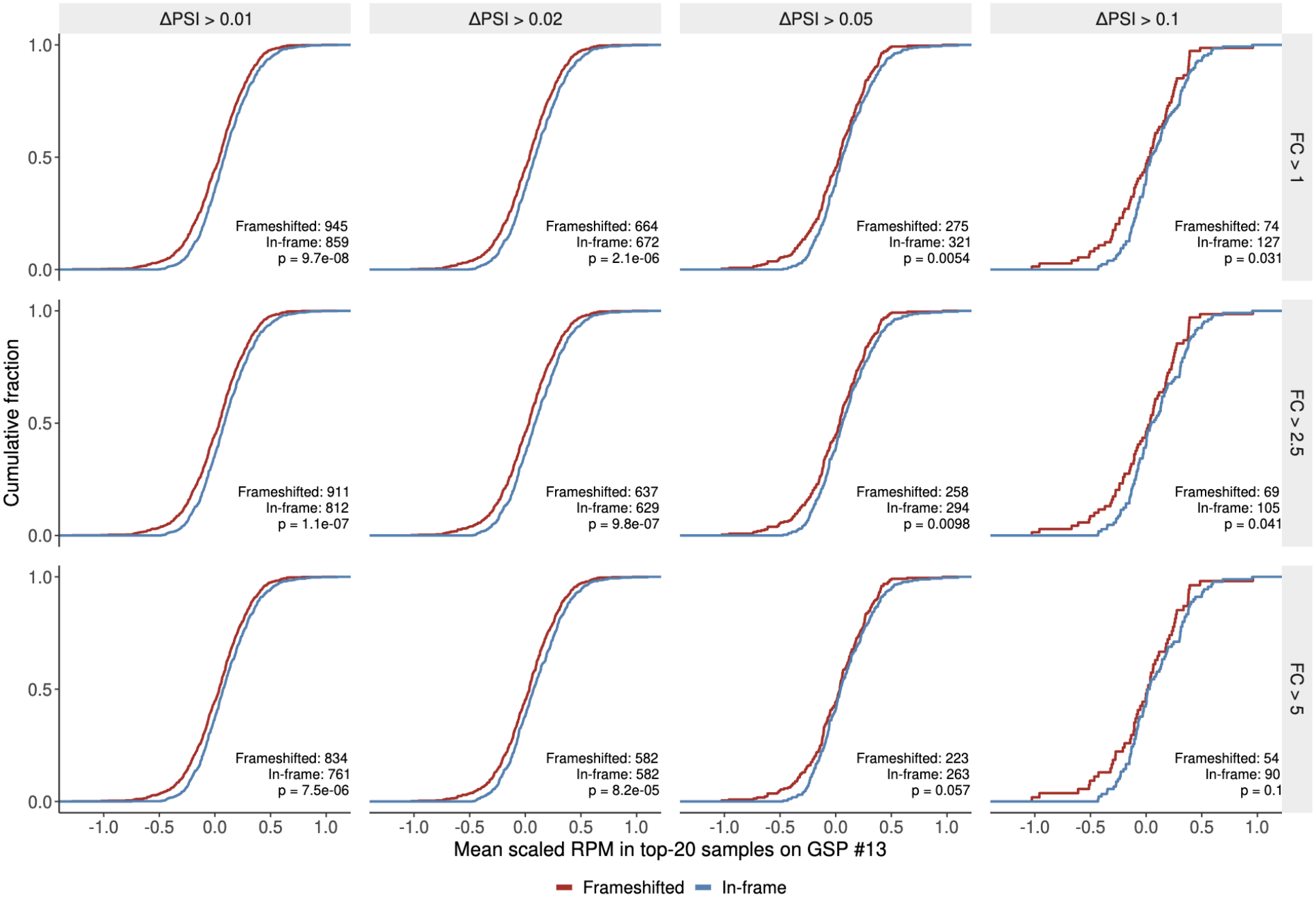
Gene expression effects of mis-spliced genes driving GSP #13. As in Fig. 3e, across ΔPSI and fold-change cutoffs. P-values from one-sided Wilcoxon rank-sum tests.

**Figure S15.**
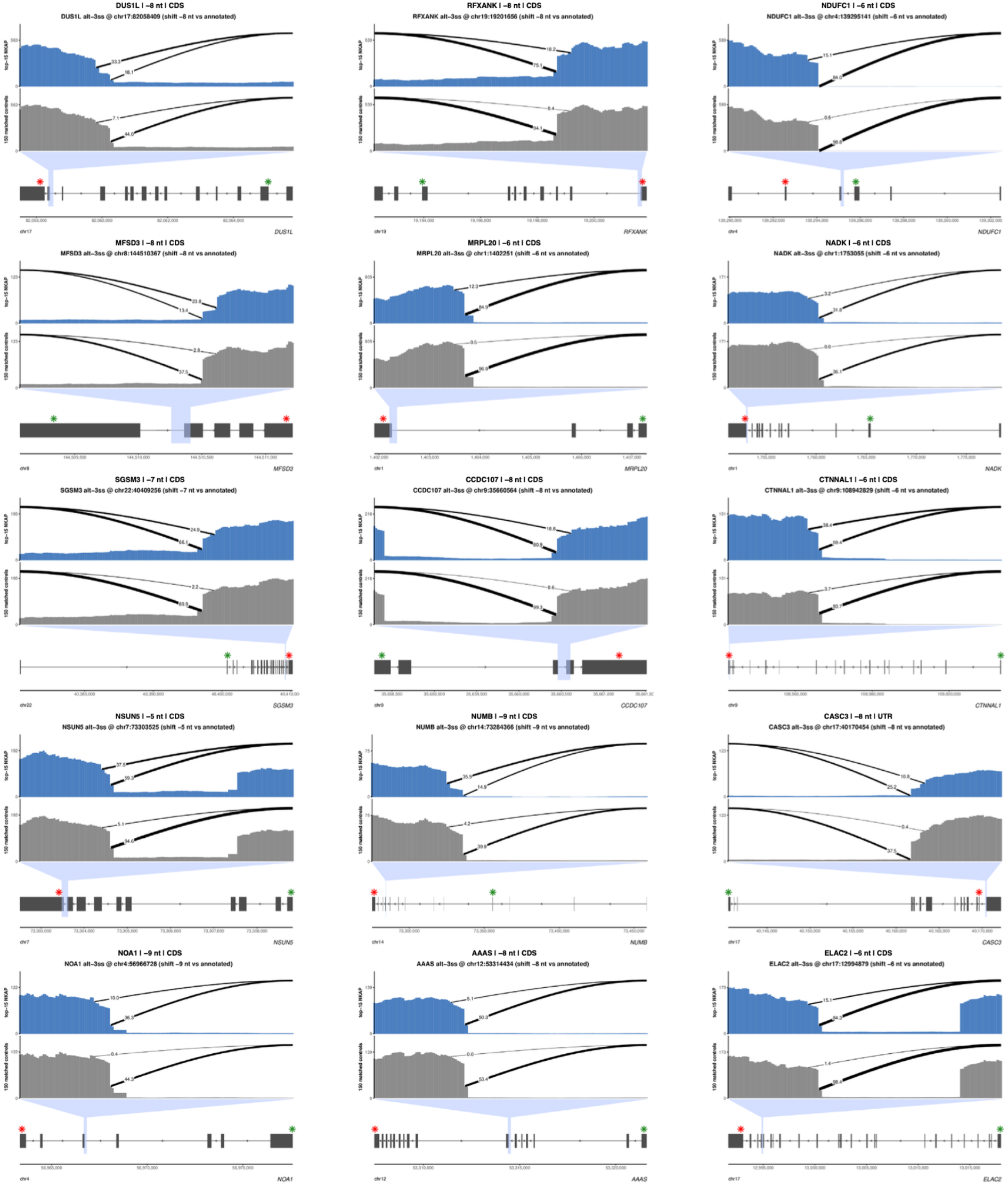
Extended sashimi plots of mis-spliced genes on GSP #13. Sashimi plots of the 15 most significant upregulated alternative 3′ss events (20v60, ΔPSI > 5%, FC > 2.5, cryptic acceptor 3–12 nt downstream of the MANE 3′ss), ranked by adjusted P and then |ΔPSI|. Each plot shows mean coverage of the top 15 samples on GSP #13 and 150 control TCGA samples matched by cohort proportion. Arcs are labelled with group-mean PSI.

**Figure S16.**
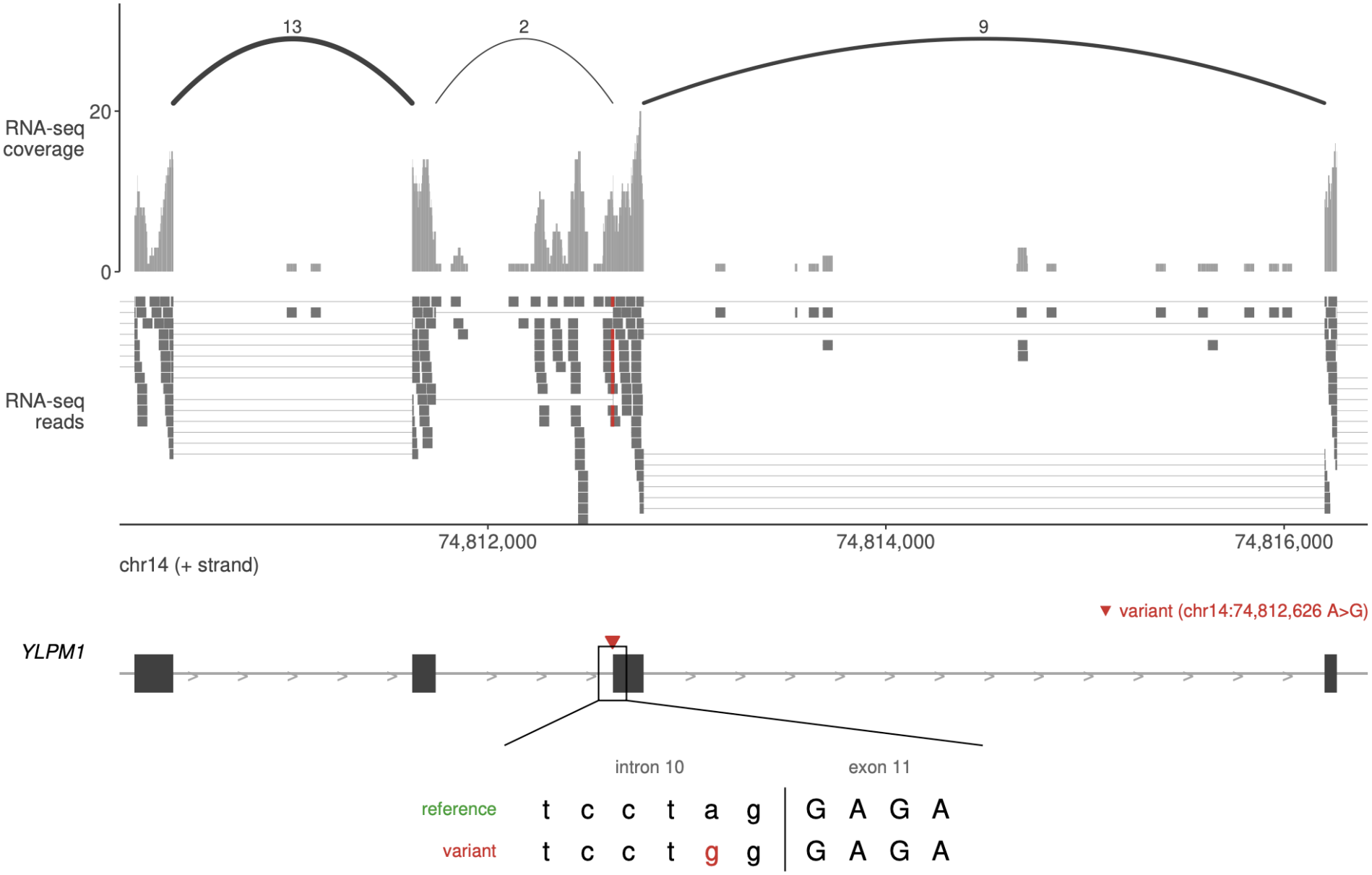
Zoom-in of *YLPM1* splice-site mutant. A splice site variant in the second-highest loaded sample upon GSP #30 destroys an acceptor, resulting in visible intron retention and low-levels of splicing, likely causing complete LoF of *YLPM1* in this sample (snaptron rail id: 869984).

**Figure S17.**
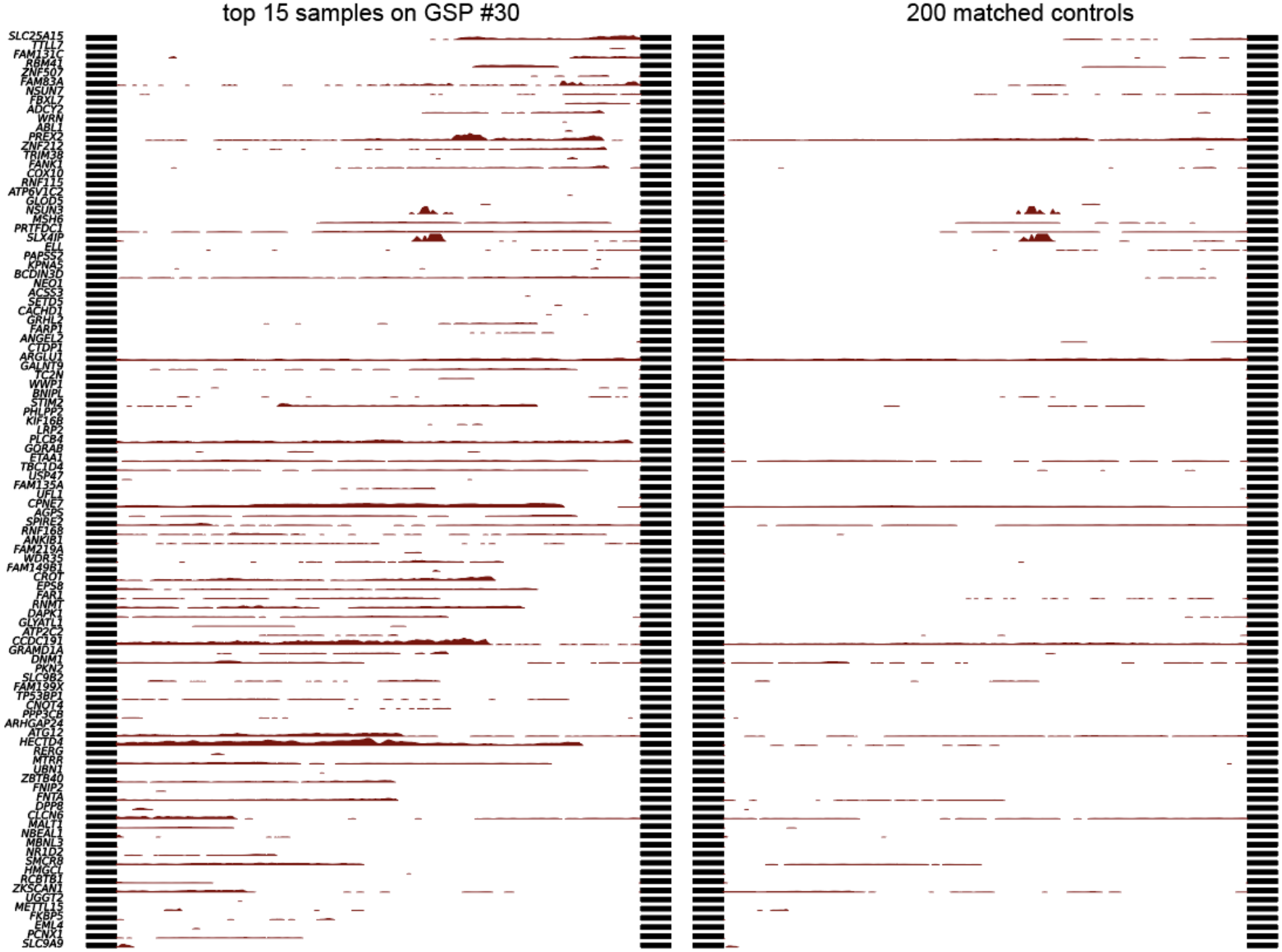
GSP #30 intron-retention. Intron coverage across the 100 introns with the largest ΔPSI unproductive (LeafCutter2-classified non-coding, non-UTR) alt 3′ss or alt 5′ss events (LeafCutter 20v60 comparison, one intron per gene). Left: mean coverage of the top 15 samples on GSP #30. Right: cohort-matched controls. Per-sample RNA-seq coverage is normalized genome-wide, averaged within each group, and expressed as a ratio to the mean coverage of the 20 bp of flanking exon on either side. Each intron is divided into equal-width bins so introns of different lengths render at the same width; bins below 0.1× the exon level are set to zero.

**Figure S18.**
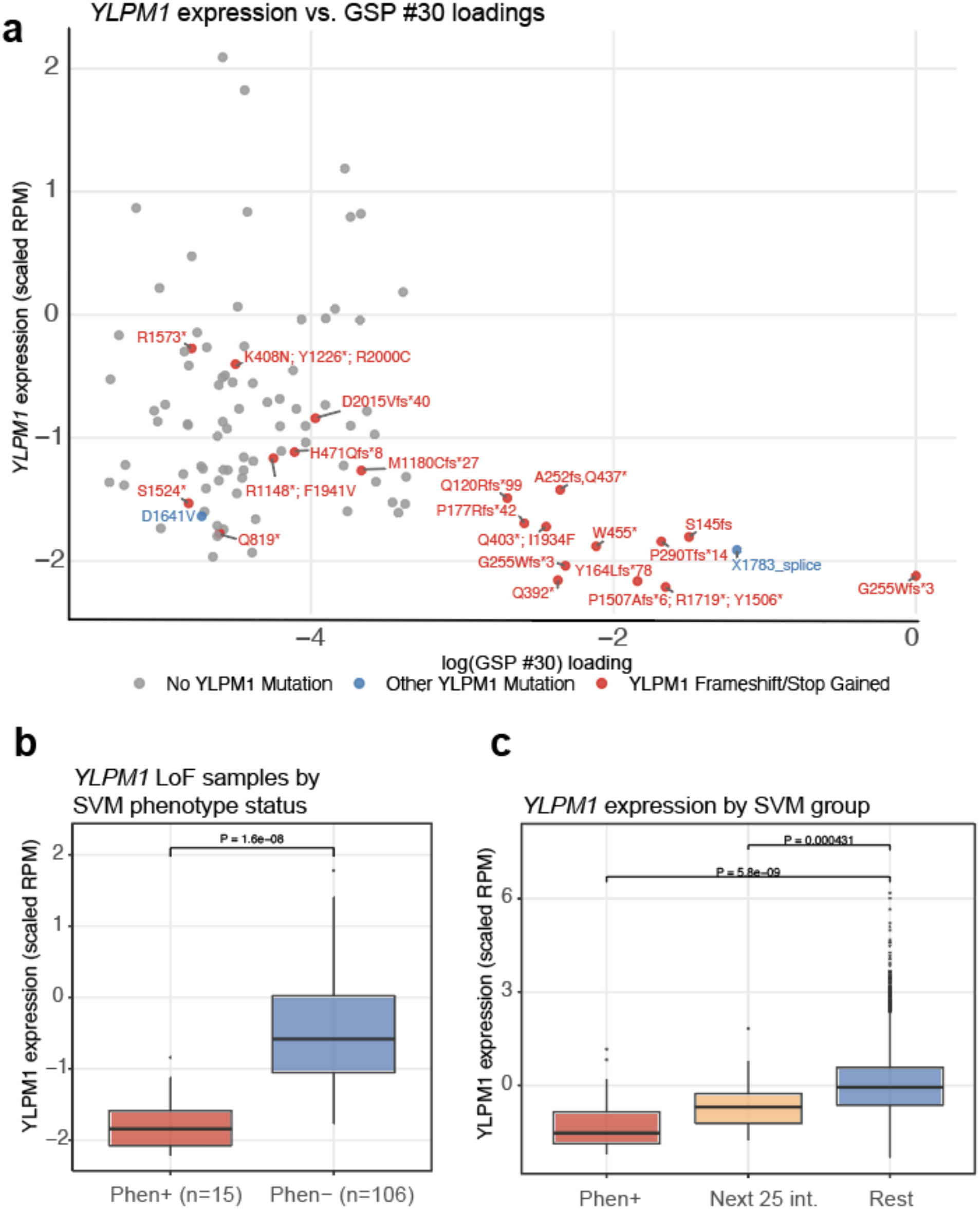
GSP #30 vs. *YLPM1* expression. **a,** Scatter plot of highly-loaded samples on GSP #30 vs. their TCGA-cohort-normalized expression of *YLPM1*. Detectable mutations labelled. **b,** *YLPM1* expression for all *YLPM1* LoF samples, stratified by GSP #30 phenotype status (found using SVM approach). **c,** *YLPM1* expression faceted by phenotype-positive samples, the closest 25 phenotype-negative intermediate samples to the decision boundary and all other samples. P-values for B and C are from two-sided Wilcoxon rank-sum tests.

**Figure S19.**
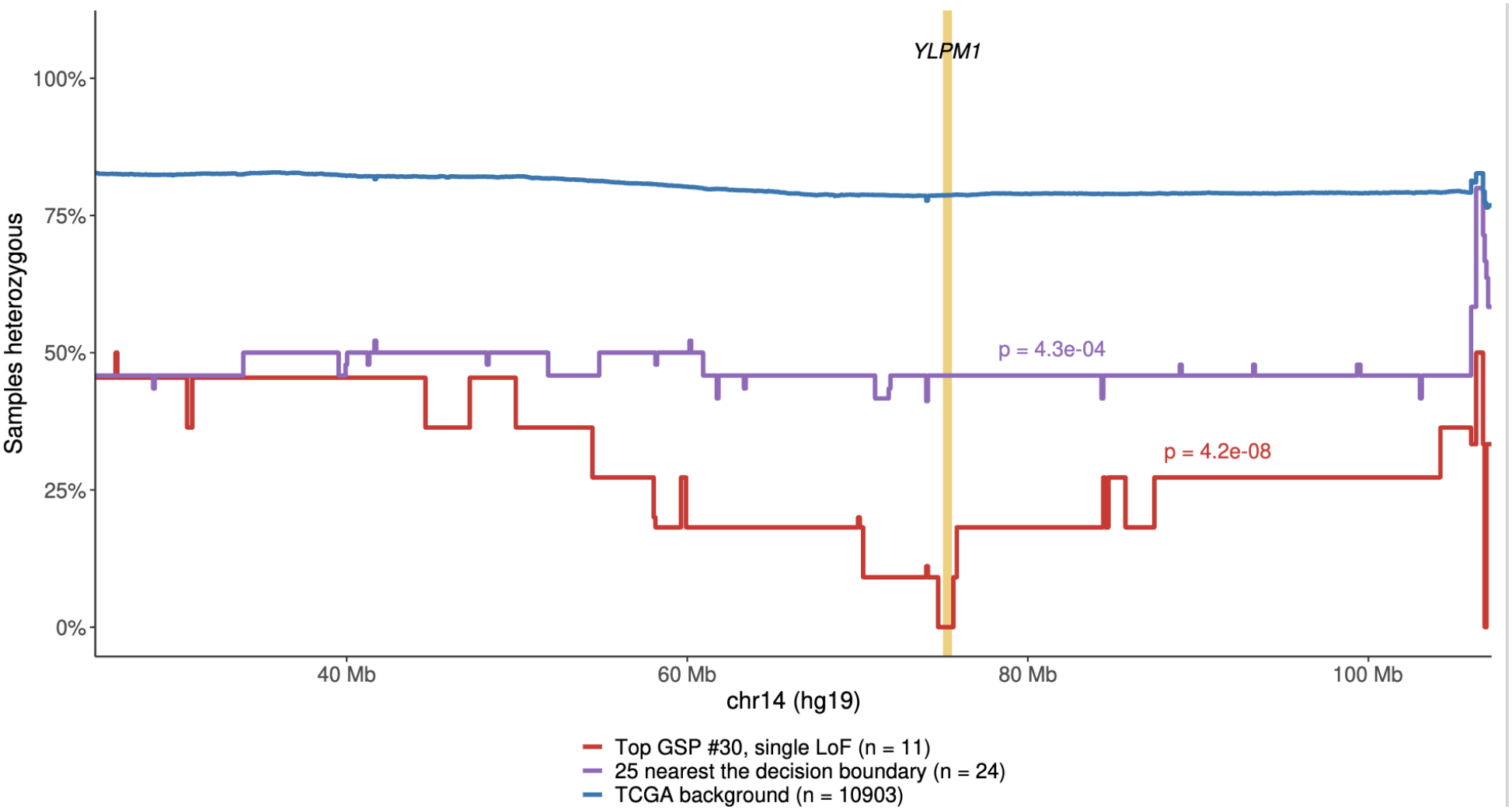
Heterozygosity around the *YLPM1* locus. Percentage of samples retaining both parental copies (PanCanAtlas ABSOLUTE) in 100 kb bins across *YLPM1* ± 50 Mb on chromosome 14. P-values from one-sided Fisher’s exact tests of LoH at the *YLPM1* locus, each group versus background.

**Figure S20.**
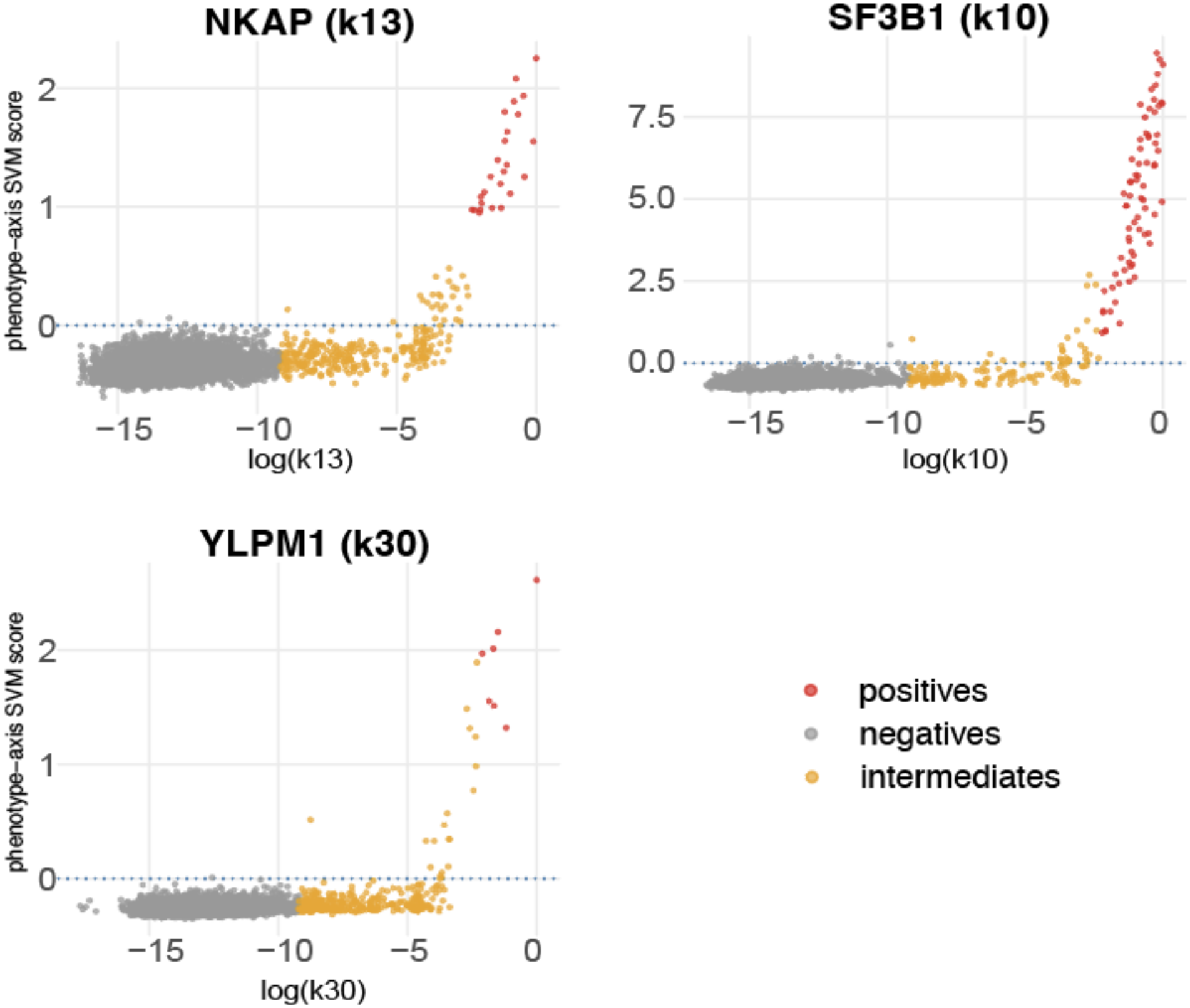
SVM method for estimating prevalence of each phenotype. Scatter plot of SVM-derived phenotype scores for GSPs #10, 13 and 30 vs. GSP loadings. Labelled positives and negatives were used to derive the decision boundary (dotted blue line).

## Supplementary Note 1. GSP #1–*IDH1* and GSP #12–*SPOP*

Using multiple methods, we identified GSPs associated with damaging mutations in individual genes (Fig. 2d), excluding GSPs dedicated to single samples. In the main text, we discussed three GSPs (#10, #13 and #30) that stratify samples with distinct splicing consequences associated with mutations in nuclear speckle proteins. These GSPs were not associated with TCGA cohort or other covariates. Their highly loaded mutant samples spanned multiple cohorts, and within a single cohort, mutants showed loadings about 10^4^-fold higher than wild-type tumors. Examples are *SF3B1*-hotspot vs other uveal melanoma (UVM) on GSP #10, and *NKAP* C-terminal / *PRPF8* RNase H variant carriers vs other endometrial carcinoma (UCEC) on GSP #13 **(Supplementary Note 1 Fig.1a, b)**.

**Supplementary Note 1 Figure 1.**
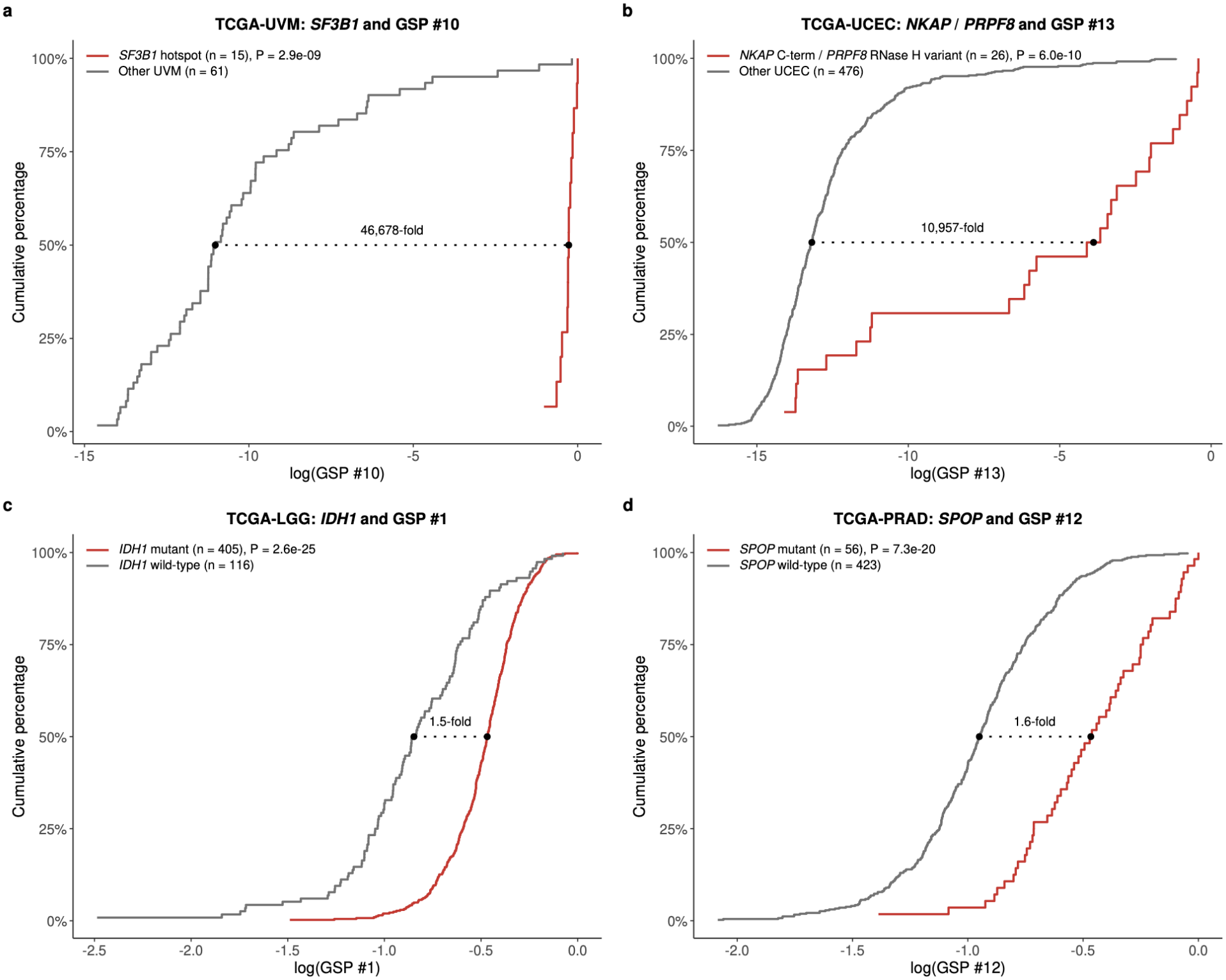
Cohort enrichment of mutation-associated GSPs. CDFs of mutation-associated GSPs from fig. 2d are shown, faceted by mutation status in relevant TCGA cohorts. P-values are from one-sided Wilcoxon rank-sum tests.

The GSP #1–*IDH1* and GSP #12–*SPOP* associations differ. Each mutation occurs almost entirely within one TCGA cohort, and that cohort as a whole loads highly on the corresponding GSP: lower-grade glioma (LGG) for GSP #1 and prostate adenocarcinoma (PRAD) for GSP #12 **(Supplementary Note 1 Fig.1c, d; 2a, b)**. *IDH1* p.R132 occurs in 405 of 521 LGG tumors with mutation calls (78%). Hotspot *SPOP* mutations (p.F133, p.W131, p.F102, p.Y87) occur in 49 of 479 TCGA PRAD tumors and in only 3 tumors outside PRAD. Within each cohort, mutant tumors had higher loadings than wild-type tumors (GSP #1: P = 2.6 × 10^-25^; GSP #12: P = 7.3 × 10^-20^, one-sided Wilcoxon rank-sum test). These differences (median loading increase of 1.5–1.6-fold) were three orders of magnitude smaller than GSPs #10 and #13. Hence GSPs #1 and #12 primarily reflect their cohorts.

We hypothesized that these associations could reflect subtle *trans* effects imparted by mutation in *IDH1* and *SPOP*, which would mean each GSP captures both mutation-related effects and cohort-related effects. Under this hypothesis, we would expect *IDH1*-mutant and *SPOP*-mutant samples from TCGA cohorts uncorrelated with GSPs #1 and #12 to show elevated loadings relative to their own cohorts.

**Supplementary Note 1 Figure 2.**
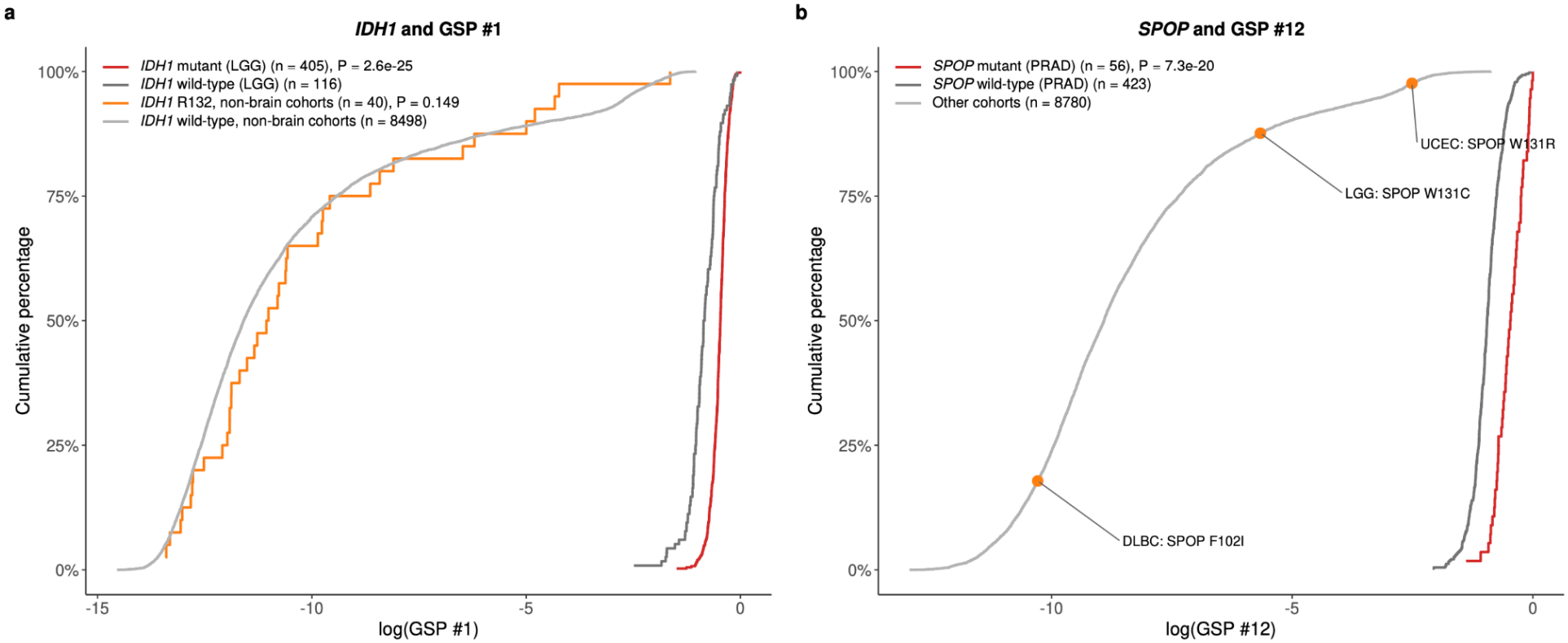
GSP loadings of out-of-cohort samples with the same mutations. CDFs of GSP #1 and #12 faceted by cohort and mutation status. P-values from one-sided Wilcoxon rank-sum tests.

Under this hypothesis, p.R132 mutants outside of LGG should show elevated loadings on GSP #1. However, the 40 non-brain p.R132 tumors did not differ from *IDH1*-wild-type non-brain tumors (P = 0.15; **Supplementary Note 1 Fig. 2a**). The 3 hotspot *SPOP* mutants outside PRAD all had lower GSP #12 loadings than every *SPOP*-wild-type PRAD tumor (**Supplementary Note 1 Fig. 2b)**. With only three samples, though, we cannot exclude a modest *SPOP*-specific contribution to GSP #12.

To test whether *IDH1* and *SPOP* mutations are nonetheless associated with splicing differences within their cohorts, we ran LeafCutter on 20 *IDH1* p.R132 vs 60 matched *IDH1-*wild-type LGG tumors, and on each *SPOP* hotspot residue vs 3 matched wild-type PRAD tumors per mutant (7–20 mutants per residue). Both comparisons identified more differentially spliced clusters than wild-type vs. wild-type LeafCutter runs of the same size within the same cohorts (LGG, *IDH1*: 2,849 vs 512; PRAD, *SPOP* p.F133: 3,115 vs 2,632). The resulting signatures replicated in held-out tumors not used in the LeafCutter runs **(Supplementary Note 1 Fig. 3a)**. The driving junctions of the corresponding GSP that LeafCutter called significant were predominantly upregulated in mutant tumors, not downregulated **(Supplementary Note 1 Fig. 3b**). These analyses show there are reproducible splicing differences associated with *IDH1* and *SPOP* mutation in LGG and PRAD, respectively.

Compared with the nuclear speckle protein mutants, far fewer junctions changed at higher thresholds for effect sizes (upregulated junctions with ΔPSI > 0.05 and fold change > 2.5, *IDH1*: 119; *SPOP* p.F133: 128; *SF3B1*: 576; *NKAP*: 687; 20v60). Consistent with the GSP loadings, the *IDH1* splicing signature was not elevated in non-brain p.R132 tumors (median percentile 56 within their own cohorts’ *IDH1*-wild-type tumors, P = 0.2, one-sided Wilcoxon signed-rank test against 0.5).

### Discussion

Our results show *IDH1*-mutant LGG and *SPOP*-mutant PRAD show reproducible splicing differences from their wild-type counterparts, and these differences contribute to GSPs #1 and #12. However, the GSPs are dominated by TCGA-cohort associations, the splicing effects are small and confined to low-usage junctions, and for *IDH1* they are absent from mutant tumors outside the brain. This distinguishes *IDH1* and *SPOP* from the mutations discussed in the main text: these are in established (*SF3B1, NKAP, PRPF8, SLU7, FAM50A*) or putative novel (*YLPM1*) splicing factors and all of them produce large, cohort-independent splicing changes. This evidence shows GSPs #1 and #12 capture subtle, tumor-type specific splicing differences associated with these mutations. The splicing differences associated with *IDH1* and *SPOP* mutation may also reflect subtype biology rather than a direct effect of these mutations on splicing, which the available data cannot distinguish.

**Supplementary Note 1, Figure 3.**
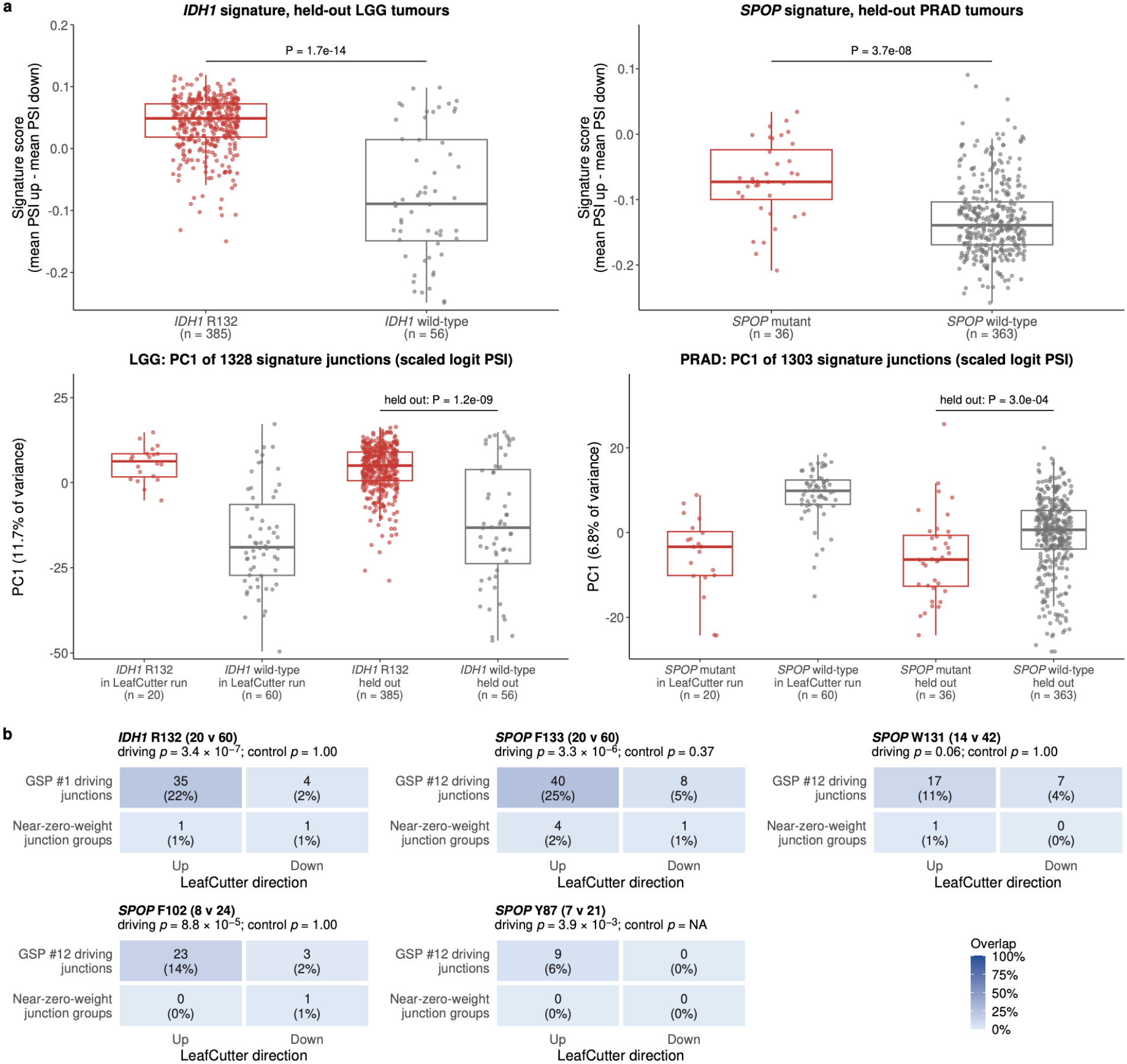
*IDH1* and *SPOP* differential splicing results replicate in held-out tumors and overlap GSP #1 and GSP #12. **a,** Top: splicing signature score in LGG and PRAD tumors not used in the LeafCutter comparisons, for mutant versus wild-type tumors. The score is mean PSI of mutant-upregulated junctions minus mean PSI of mutant-downregulated junctions (cluster-adjusted P < 0.05, |ΔPSI| > 0.05). P-values are from one-sided Wilcoxon rank-sum tests. Bottom: PC1 of scaled logit PSI over the same signature junctions across all tumors in each cohort, split by mutation status and by whether the tumor was in the LeafCutter comparison or held out. P-values are from two-sided Wilcoxon rank-sum tests comparing held-out mutant with held-out wild-type tumors. **b,** Overlap of the alternative 3′/5′ss junctions driving GSP #1 (*IDH1*) or GSP #12 (*SPOP*) (top row) with junctions upregulated or downregulated in each mutant-versus-wild-type LeafCutter comparison (cluster-adjusted P < 0.05). As a control (bottom row), the same splice types are taken from the 250 gene–factor pairs whose loading on that GSP is closest to zero, processed identically and excluding any driving junction. Cells give the overlap count and the percentage of the set. P-values are from two-sided exact binomial tests of upregulated versus downregulated overlaps (p₀ = 0.5), computed separately for driving and control junctions.

**Supplementary Note 1, Figure 4.**
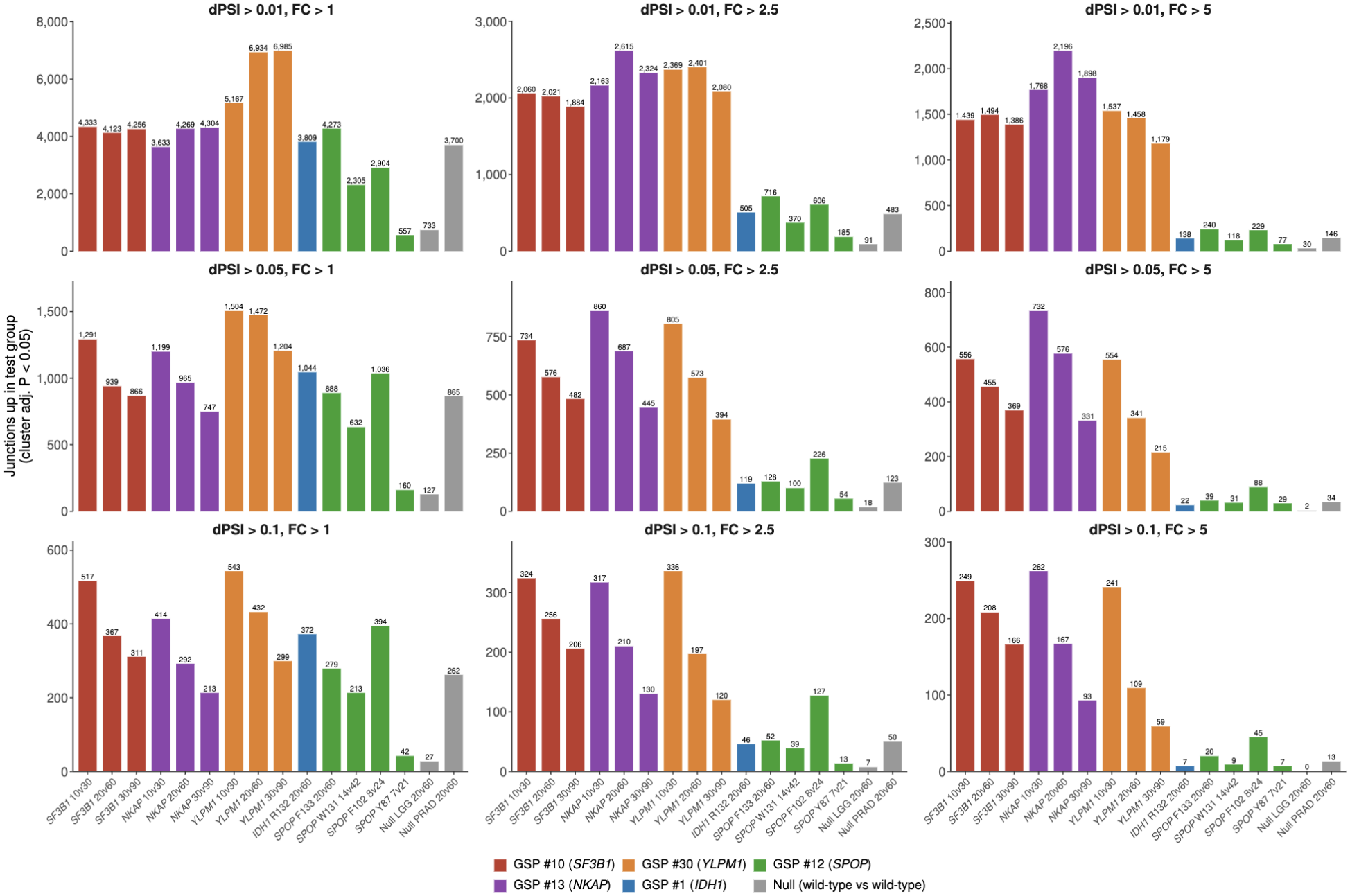
Splicing changes in the *IDH1* and *SPOP* comparisons are smaller than in the splicing-factor programs. Number of junctions upregulated in the test group (GSP-high or mutant tumors) in significant LeafCutter clusters from genes with MANE-select transcripts (Benjamini–Hochberg adjusted P < 0.05), at increasing effect-size thresholds: ΔPSI > 0.01, 0.05 or 0.10 (rows) and PSI fold change > 1, 2.5 or 5 (columns). Bars are coloured by the GSP each comparison belongs to: GSP #10 (*SF3B1*), GSP #13 (*NKAP*), GSP #30 (*YLPM1*), GSP #1 (*IDH1*) and GSP #12 (*SPOP*). Grey bars are null comparisons of wild-type versus wild-type tumors within LGG and PRAD.

## Supplementary Note 2: NKAP-related syndrome

NKAP-related syndrome is a rare X-linked disorder associated with developmental delay, intellectual disability, cardiac issues among other phenotypes. It was identified in a cohort of ten patients in 2019^1^, and has been further identified in additional patients^2,3^. Notably, all causal mutations of this disorder are in the C-terminal region of NKAP (p.R330C, p.R330H, p.R333Q, p.I337T, p.R360C, p.R361Q), the same region we associated with aberrant 3’-splice site selection across the transcriptome.

**Supplementary Note 2, Figure 1.**
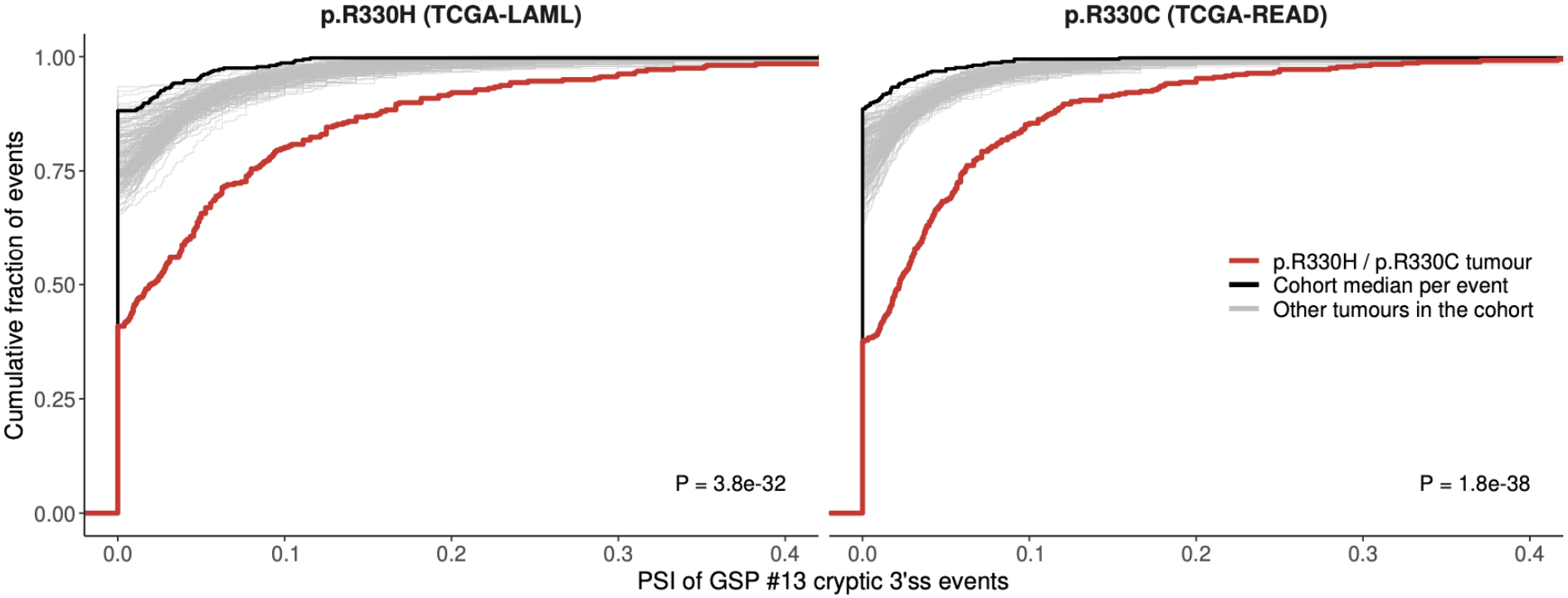
p.R330 TCGA samples show the GSP #13 splicing signature. TCGA tumors carrying *NKAP* p.R330H and p.R330C show the GSP #13 splicing signature. Empirical CDFs of PSI over the GSP #13 cryptic 3′ss events (alt 3′ss −8 to +20 nt from the MANE 3′ss; *NKAP* 20v60 LeafCutter comparison, ΔPSI > 0.05, FC > 2.5) in TCGA-LAML (left) and TCGA-READ (right). Red: the p.R330H or p.R330C tumor. Black: the cohort median PSI per event. Grey: each other tumor in the cohort. P-values from paired one-sided Wilcoxon signed-rank tests of the carrier’s PSI against the cohort median across events.

Additionally, two samples in TCGA match these mutants exactly. One rectum adenocarcinoma (READ) tumor has the somatic mutation p.R330C, and we found one LAML sample to carry p.R330H (this was excluded from analysis in the main text, as it was filtered out for technical factors prior to generation of GSPs). The p.R330H variant was absent from public calls; we confirmed it from the GDC BAMs (tumor WXS 17/19 reads, RNA-seq 40/40). Reads also appeared in the matched normal (9/42), consistent with contamination of the skin-derived normal common in TCGA-LAML^4^, since a germline variant in this male patient would be hemizygous. The READ tumor was the 25th-highest loaded sample on GSP #13 and was classified as phenotype-positive as its GSP-loading was > 0.1. Differential splicing analysis from high-loading samples on GSP #13, for which neither of these samples was used, confirmed robust recapitulation of the aberrant 3’ss phenotype in these two samples **(Supplementary Note 2 Figure 1)**. We hypothesize that the downstream splicing consequences of NKAP C-terminal mutations may underlie the phenotype of this syndrome.

## References

1. Bradley, R. K. & Anczuków, O. RNA splicing dysregulation and the hallmarks of cancer. Nat. Rev. Cancer 23, 135–155 (2023).

2. Kahles, A. et al. Comprehensive Analysis of Alternative Splicing Across Tumors from 8,705 Patients. Cancer Cell 34, 211–224.e6 (2018).

3. Yoshida, K. et al. Frequent pathway mutations of splicing machinery in myelodysplasia. Nature 478, 64–69 (2011).

4. Darman, R. B. et al. Cancer-Associated SF3B1 Hotspot Mutations Induce Cryptic 3′ Splice Site Selection through Use of a Different Branch Point. Cell Rep. 13, 1033–1045 (2015).

5. Seiler, M. et al. Somatic Mutational Landscape of Splicing Factor Genes and Their Functional Consequences across 33 Cancer Types. Cell Rep. 23, 282–296.e4 (2018).

6. Anczuków, O. & Krainer, A. R. Splicing-factor alterations in cancers. RNA 22, 1285–1301 (2016).

7. Inoue, D. et al. Spliceosomal disruption of the non-canonical BAF complex in cancer. Nature 574, 432–436 (2019).

8. Maguire, S. L. et al. SF3B1 mutations constitute a novel therapeutic target in breast cancer. J. Pathol. 235, 571–580 (2015).

9. Alsafadi, S. et al. Cancer-associated SF3B1 mutations affect alternative splicing by promoting alternative branchpoint usage. Nat. Commun. 7, 10615 (2016).

10. Lee, S. C.-W. et al. Synthetic Lethal and Convergent Biological Effects of Cancer-Associated Spliceosomal Gene Mutations. Cancer Cell 34, 225–241.e8 (2018).

11. Kim, W. J. et al. Mis-splicing-derived neoantigens and cognate TCRs in splicing factor mutant leukemias. Cell 188, 3422–3440.e24 (2025).

12. Kwok, D. W. et al. Tumour-wide RNA splicing aberrations generate actionable public neoantigens. Nature 639, 463–473 (2025).

13. Li, Y. I. et al. Annotation-free quantification of RNA splicing using LeafCutter. Nat. Genet. 50, 151–158 (2018).

14. Shen, S., et al. rMATS: Robust and flexible detection of differential alternative splicing from replicate RNA-Seq data. Proc. Natl. Acad. Sci. 111, E5593–E5601 (2014).

15. Vaquero-Garcia, J. et al. A new view of transcriptome complexity and regulation through the lens of local splicing variations. eLife 5, e11752 (2016).

16. Zhang, J. et al. Characterization of the SF3B1–SUGP1 interface reveals how numerous cancer mutations cause mRNA missplicing. Genes Dev. 37, 968–983 (2023).

17. Alsafadi, S. et al. Genetic alterations of SUGP1 mimic mutant-SF3B1 splice pattern in lung adenocarcinoma and other cancers. Oncogene 40, 85–96 (2021).

18. Carbonetto, P., Sarkar, A., Wang, Z. & Stephens, M. Non-negative matrix factorization algorithms greatly improve topic model fits. Preprint at http://arxiv.org/abs/2105.13440 (2022).

19. Wilks, C. et al. recount3: summaries and queries for large-scale RNA-seq expression and splicing. Genome Biol. 22, 323 (2021).

20. Wilks, C., Gaddipati, P., Nellore, A. & Langmead, B. Snaptron: querying splicing patterns across tens of thousands of RNA-seq samples. Bioinformatics 34, 114–116 (2018).

21. Carbonetto, P. et al. GoM DE: interpreting structure in sequence count data with differential expression analysis allowing for grades of membership. Genome Biol. 24, 236 (2023).

22. Kim, K. H. & Roberts, C. W. M. Targeting EZH2 in cancer. Nat. Med. 22, 128–134 (2016).

23. Rivera, O. D., et al. Alternative splicing redefines landscape of commonly mutated genes in acute myeloid leukemia. Proc. Natl. Acad. Sci. 118, e2014967118 (2021).

24. Redig, A. J. et al. Clinical and Molecular Characteristics of NF1-Mutant Lung Cancer. Clin. Cancer Res. 22, 3148–3156 (2016).

25. Tlemsani, C. et al. NF1 mutations identify molecular and clinical subtypes of lung adenocarcinomas. Cancer Med. 8, 4330–4337 (2019).

26. Labreche, K. et al. TCF12 is mutated in anaplastic oligodendroglioma. Nat. Commun. 6, 7207 (2015).

27. Chen, J., Elfiky, A., Han, M., Chen, C. & Saif, M. W. The Role of Src in Colon Cancer and Its Therapeutic Implications. Clin. Colorectal Cancer 13, 5–13 (2014).

28. Zhu, X. et al. Identification of functional cooperative mutations of SETD2 in human acute leukemia. Nat. Genet. 46, 287–293 (2014).

29. Cheng, J. et al. Accurate proteome-wide missense variant effect prediction with AlphaMissense. Science 381, eadg7492 (2023).

30. Bak-Gordon, P. & Manley, J. L. SF3B1: from core splicing factor to oncogenic driver. RNA 31, 314–332 (2025).

31. Gozani, O., Potashkin, J. & Reed, R. A Potential Role for U2AF-SAP 155 Interactions in Recruiting U2 snRNP to the Branch Site. Mol. Cell. Biol. 18, 4752–4760 (1998).

32. Bland, P. et al. SF3B1 hotspot mutations confer sensitivity to PARP inhibition by eliciting a defective replication stress response. Nat. Genet. 55, 1311–1323 (2023).

33. Liu, Z. et al. Pan-cancer analysis identifies mutations in SUGP1 that recapitulate mutant SF3B1 splicing dysregulation. Proc. Natl. Acad. Sci. 117, 10305–10312 (2020).

34. Zhu, K. et al. SPOP-containing complex regulates SETD2 stability and H3K36me3-coupled alternative splicing. Nucleic Acids Res. 45, 92–105 (2017).

35. Chen, D. et al. Identification of a nuclear protein that promotes NF-κB activation. Biochem. Biophys. Res. Commun. 310, 720–724 (2003).

36. Dybkov, O. et al. Regulation of 3′ splice site selection after step 1 of splicing by spliceosomal C* proteins. Sci. Adv. 9, eadf1785 (2023).

37. Fica, S. M., Oubridge, C., Wilkinson, M. E., Newman, A. J. & Nagai, K. A human postcatalytic spliceosome structure reveals essential roles of metazoan factors for exon ligation. Science 363, 710–714 (2019).

38. Atkinson, R. et al. PRPF8-mediated dysregulation of hBrr2 helicase disrupts human spliceosome kinetics and 5′-splice-site selection causing tissue-specific defects. Nat. Commun. 15, 3138 (2024).

39. Burgute, B. D. et al. NKAP is a novel RS-related protein that interacts with RNA and RNA binding proteins. Nucleic Acids Res. 42, 3177–3193 (2014).

40. Fair, B. et al. Global impact of unproductive splicing on human gene expression. Nat. Genet. 56, 1851–1861 (2024).

41. Sutherland, H. G. E. et al. Large-scale identification of mammalian proteins localized to nuclear sub-compartments. Hum. Mol. Genet. 10, 1995–2011 (2001).

42. Ulke-Lemée, A. et al. The nuclear PP1 interacting protein ZAP3 (ZAP) is a putative nucleoside kinase that complexes with SAM68, CIA, NF110/45, and HNRNP-G. Biochim. Biophys. Acta BBA - Proteins Proteomics 1774, 1339–1350 (2007).

43. Armstrong, L. et al. A role for nucleoprotein Zap3 in the reduction of telomerase activity during embryonic stem cell differentiation. Mech. Dev. 121, 1509–1522 (2004).

44. Xie, F. et al. Genomic and transcriptomic landscape of human gastrointestinal stromal tumors. Nat. Commun. 15, 9495 (2024).

45. Serrano, C. et al. Multiomic Landscape of Gastrointestinal Stromal Tumors in a Real-World Patient Cohort of 1,427 Cases. Clin. Cancer Res. OF1–OF14 (2026) doi:10.1158/1078-0432.CCR-25-4596.

46. Beauchamp, E. M. et al. ZBTB33 Is Mutated in Clonal Hematopoiesis and Myelodysplastic Syndromes and Impacts RNA Splicing. Blood Cancer Discov. 2, 500–517 (2021).

47. Bernstein, N. et al. Analysis of somatic mutations in whole blood from 200,618 individuals identifies pervasive positive selection and novel drivers of clonal hematopoiesis. Nat. Genet. 56, 1147–1155 (2024).

48. Zeng, Y. et al. Profiling lariat intermediates reveals genetic determinants of early and late co-transcriptional splicing. Mol. Cell 82, 4681–4699.e8 (2022).

49. Amit, M. et al. Differential GC Content between Exons and Introns Establishes Distinct Strategies of Splice-Site Recognition. Cell Rep. 1, 543–556 (2012).

50. Vostrukhina, O. A. et al. An MSH6 germline pathogenic variant p.Gly162Ter associated with Lynch syndrome. Hum. Genome Var. 9, 37 (2022).

51. Baglietto, L. et al. Risks of Lynch Syndrome Cancers for MSH6 Mutation Carriers. JNCI J. Natl. Cancer Inst. 102, 193–201 (2010).

52. Cuella-Martin, R. et al. 53BP1 Integrates DNA Repair and p53-Dependent Cell Fate Decisions via Distinct Mechanisms. Mol. Cell 64, 51–64 (2016).

53. Bartkova, J. et al. DNA damage response mediators MDC1 and 53BP1: constitutive activation and aberrant loss in breast and lung cancer, but not in testicular germ cell tumours. Oncogene 26, 7414–7422 (2007).

54. Squatrito, M., Vanoli, F., Schultz, N., Jasin, M. & Holland, E. C. 53BP1 Is a Haploinsufficient Tumor Suppressor and Protects Cells from Radiation Response in Glioma. Cancer Res. 72, 5250–5260 (2012).

55. Boultwood, J. et al. Frequent mutation of the polycomb-associated gene ASXL1 in the myelodysplastic syndromes and in acute myeloid leukemia. Leukemia 24, 1062–1065 (2010).

56. Inoue, D. et al. Myelodysplastic syndromes are induced by histone methylation–altering *ASXL1* mutations. J. Clin. Invest. 123, 4627–4640 (2013).

57. Varela, I. et al. Exome sequencing identifies frequent mutation of the SWI/SNF complex gene PBRM1 in renal carcinoma. Nature 469, 539–542 (2011).

58. Fiordaliso, S. K. et al. Missense Mutations in *NKAP* Cause a Disorder of Transcriptional Regulation Characterized by Marfanoid Habitus and Cognitive Impairment. Am. J. Hum. Genet. 105, 987–995 (2019).

59. Xu, X. et al. From phenotype to mechanism: Prenatal spectrum of NKAP mutation-related disorder and its pathogenesis inducing congenital heart disease. J. Cell. Mol. Med. 28, e18305 (2024).

60. Leitão, E. et al. Systematic analysis of snRNA genes reveals frequent RNU2-2 variants in dominant and recessive developmental and epileptic encephalopathies. Nat. Genet. 1–16 (2026) doi:10.1038/s41588-026-02547-5.

61. Nava, C. et al. Dominant variants in major spliceosome U4 and U5 small nuclear RNA genes cause neurodevelopmental disorders through splicing disruption. Nat. Genet. 1–15 (2025) doi:10.1038/s41588-025-02184-4.

62. Lee, Y.-R. et al. Mutations in FAM50A suggest that Armfield XLID syndrome is a spliceosomopathy. Nat. Commun. 11, 3698 (2020).

63. Najar, C. F. B. A. et al. Genetic and functional analysis of unproductive splicing using LeafCutter2. 2025.04.06.646893 Preprint at 10.1101/2025.04.06.646893 (2025).

64. Stephens, M. False discovery rates: a new deal. Biostatistics 18, 275–294 (2017).

65. McLaren, W. et al. The Ensembl Variant Effect Predictor. Genome Biol. 17, 122 (2016).

## Supplementary References

1. Fiordaliso, S. K. et al. Missense Mutations in *NKAP* Cause a Disorder of Transcriptional Regulation Characterized by Marfanoid Habitus and Cognitive Impairment. Am. J. Hum. Genet. 105, 987–995 (2019).

2. Xu, X. et al. From phenotype to mechanism: Prenatal spectrum of NKAP mutation-related disorder and its pathogenesis inducing congenital heart disease. J. Cell. Mol. Med. 28, e18305 (2024).

3. Goel, H., O’Donnell, S., Roscioli, T. & Hart, F. Another case of nuclear speckleopathy due to a novel NKAP pathogenic variant. Clin. Dysmorphol. 33, 79–82 (2024).

4. Tyner, J. W. et al. Functional Genomic Landscape of Acute Myeloid Leukemia. Nature 562, 526–531 (2018).

